# NeuroSeq: A Functional Network Method for Analyzing Sets of Neural Spike Trains

**DOI:** 10.64898/2026.12.13.773529

**Authors:** Greg Owanga, Katherine E. Odegaard, Roberto Vincis, Richard Bertram

## Abstract

Cortical populations traverse metastable states, but inferring state sequences from spike trains usually means fitting a generative model with a prespecified number of states to short, trial-aligned windows. We introduce *NeuroSeq*, which defines states by the community structure of functional networks inferred from simultaneously recorded neurons and detects transitions as stable network reconfigurations. *NeuroSeq* infers the number of states from the data and uses a fixed parameterization that does not grow with ensemble size, so it applies to long continuous recordings. In synthetic spike trains, *NeuroSeq* localized transitions to the resolution set by its analysis window and recovered state identities as the repertoire increased. Applied to a continuous gustatory cortex recording, *NeuroSeq* inferred session-wide metastable states shared across stimuli, enabling tastant decoding. We further validated *NeuroSeq* on a public Neuropixels dataset, recovering metastable states in visual cortex and dentate gyrus that covaried with stimulus contrast and locomotion.

## Introduction

A central challenge in neuroscience is to explain the time-varying, population-level neural dynamics underlying perception, cognition, and behavior. Because single neurons encode limited features, these functions are thought to emerge from coordinated activity across neural ensembles^1–3^. Neural circuits often traverse sequences of metastable states—transiently stable population-activity patterns lasting hundreds of milliseconds^4–9^.

Metastable states are proposed to organize cortical computation^5,6,8,10^. Human neuroimaging and electrophysiology link metastable patterns to working memory maintenance and intentional control^11–13^. In non-human primate prefrontal and parietal cortex, metastable dynamics track task performance, vary with attentional demands, and covary with choice-related behavior^14–16^. In rodent gustatory insular cortex, metastable states encode sensory features, reflect anticipatory and expectation-related variables, and relate to downstream action planning^17–22^. Together, evidence across species suggests that metastable states provide a computational substrate for transforming sensory inputs into flexible, context-dependent behavior.

Recent advances in neural recording methodologies, including high-density silicon probe arrays^23^, enable the simultaneous observation of large neuronal populations in behaving animals while sensory stimuli and behavioral events are continuously acquired. However, analytical methods for the detection and characterization of metastable neural states have not advanced at a pace commensurate with the growing scale and complexity of these datasets. Hidden Markov models (HMMs) represent a canonical framework for this problem and have been widely applied to infer sequences of latent states from cortical spike-train recordings^6,10,16,24^. Across this body of work, four major practical limitations are frequently emphasized.

First, the number of fitted parameters increases linearly with ensemble size and quadratically with the number of different states^25,26^. Second, the number of latent states must be specified *a priori* ; it is not directly inferred from a single model fit and is therefore typically determined either via a model-selection criterion evaluated across multiple candidate values (each requiring refitting) or by manual choice^10,26^. Third, low self-transition probabilities are a natural consequence of large state numbers and can yield implausibly rapid switching between states, which is unlikely to reflect physiological dynamics and has motivated the development of “sticky” model variants^26^. Fourth, an HMM assumes a single, time-homogeneous transition matrix and one set of emission rates for all observations entered into the fit. HMMs are usually fit to short, trial-aligned windows rather than continuous recordings, pooling repeated presentations of the same condition (e.g., a stimulus) so states and transitions occur often enough to estimate emissions and transition parameters reliably^6,26^. This creates a trade-off for comparing experimental conditions. Fitting separate models yields condition-specific states that must be aligned for cross-condition inference. Fitting a single model makes states directly comparable but imposes shared topology and parameters across conditions, which can mask condition-dependent dynamic differences of interest.

We introduce ***NeuroSeq***, a framework for analyzing spike-train data from multi-electrode recordings that leverages functional network representations rather than specifying an explicit generative model of spiking. Analogous to HMMs, *NeuroSeq* represents the activity of simultaneously recorded neuronal populations as a temporal sequence of metastable states. Unlike an HMM, however, each state is defined operationally by the community structure of an inferred functional network over the recorded neurons, and state transitions are detected as reconfigurations of this network. In practice, *NeuroSeq* implements this idea through a multiscale analysis pipeline that (i) localizes candidate transition times, (ii) groups the resulting segments into a state repertoire, and (iii) relates the inferred state sequence to external stimuli and behavioral covariates. Because *NeuroSeq* does not fit a generative model, it does not impose distributional assumptions on within-state spike-count statistics, nor does it assume a particular parametric form for the state-transition dynamics.

The parameterization of *NeuroSeq* is limited and fixed, and does not scale with ensemble size, recording duration, or the number of inferred states. Because states are estimated directly from the observed data, no a priori specification of model order is required, and there is no need to repeat fitting for selection over multiple candidate number of states. Unrealistically rapid switching is mitigated by retaining a putative transition only if the associated change in community structure remains stable upon re-evaluation over longer temporal windows; additionally, consecutive intervals assigned to the same state class are subsequently merged. Furthermore, since neither a transition matrix nor stationary emission rates are estimated, and each state is characterized using its own recording segment rather than via repeated instantiations, the method is directly applicable to continuous time series. As a consequence, states are defined independently of experimental condition labels, a single state repertoire is shared across all conditions within a session, and relevant stimulus- and/or behavior-related variables are incorporated only after the state sequence has been inferred.

Compared with common latent-state generative approaches, *NeuroSeq* defines each state by an explicit network object: the community structure of a functional network estimated from the simultaneously recorded neurons. This yields three practical advantages for modern datasets: (1) transitions are detected as stable network reconfigurations rather than as changes in a fitted latent trajectory, (2) the number of state classes is inferred from the data without repeated refitting over candidate model orders, and (3) a single session-wide set of state classes can be inferred from long continuous recordings and then related post hoc to multiple experimental and behavioral covariates.

We evaluated *NeuroSeq* using synthetic spike trains generated by a Markov-modulated Poisson process^26^, for which the full state sequence and the exact timing of all state transitions are known. As a standard point of reference for spike-train state inference, we also benchmarked *NeuroSeq* against the Poisson hidden Markov model (PHMM) and its sticky variant (sPHMM)^26^; this comparison is intended to provide context relative to the common and widely used approach, not to claim that HMMs are tailored to the long, continuous regime that *NeuroSeq* targets. Across a range of ensemble sizes and recording durations, we assessed whether each method (a) recovers the true number of state transitions, (b) localizes transition times, and (c) assigns state identities. In most analyses, both PHMMs were provided with the true number of states, thereby separating inference accuracy from model selection; where computationally tractable, we also report PHMM results with model selection.

Finally, we applied *NeuroSeq* to two experimental datasets. First, we analyzed a continuous recording from gustatory cortex (GC), the primary cortical area for taste^27–29^, where metastable dynamics have been extensively characterized^6,22,30^. Second, we analyzed a publicly available Neuropixels dataset^31^ with simultaneous recordings from primary visual cortex and dentate gyrus, providing a test on larger ensembles and on brain regions outside GC. To facilitate open-source implementation of *NeuroSeq*, a graphical user interface, source code, and example data are available at *https://github.com/rbertram/NeuroSeq*.

## Results

### *NeuroSeq* represents spike trains as a sequence of metastable states

Here we describe the *NeuroSeq* pipeline and assess its ability to recover metastable state sequences in the long, continuous-recording regime. The key idea is to track how the community structure of a functional network over the recorded neurons changes over time, and to interpret stable reconfigurations as state transitions. We then use synthetic data with known ground truth and two experimental datasets to assess transition localization, state identification, and post hoc alignment to withheld covariates.

*NeuroSeq* uses the spike times of simultaneously recorded neurons to infer the sequence of metastable states, along with the corresponding state transition times. The analysis is organized across three scales (Fig. 1A): the microscale locates candidate transitions, the mesoscale decides which of the resulting intervals are the same state, and the macroscale relates the resulting sequence to stimuli and behavior. The microscale and mesoscale run without further input; the user provides the spike times and the parameters at the outset, and behavioral or stimulus events at the end if the macroscale is to be used (Fig. 1A).

**Figure 1:**
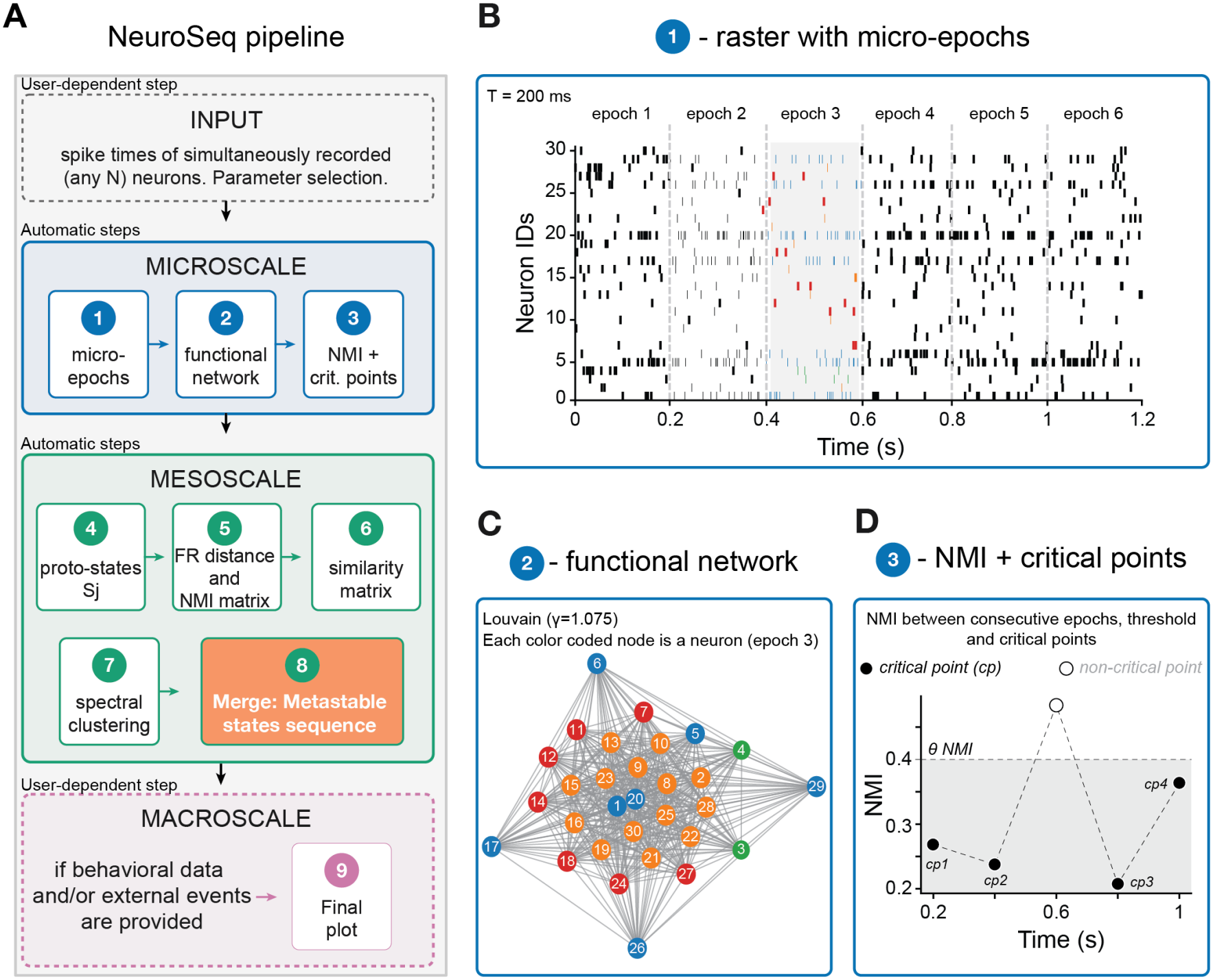
The *NeuroSeq* pipeline and the microscale analysis. **(A)** Overview of the pipeline. The spike times of simultaneously recorded neurons, together with a small set of parameters, are the only input. The analysis then proceeds automatically through the microscale and mesoscale stages (steps 1–8), and ends with an optional, user-dependent macroscale stage (step 9) in which the recovered state sequence is related to behavior or to external events. The circled numbers in panels B–D indicate the corresponding pipeline steps. **(B)** A raster plot of 30 synthetic neural spike trains generated by a Markov model with 6 states, showing the first 1.2 s of the recording. In the microscale analysis the time is partitioned into uniform intervals of duration *T*, in this case 200 ms, that we refer to as “micro-epochs”. The spikes in the third micro-epoch (shaded) are color coded according to the community that they are part of. **(C)** A functional network graph of micro-epoch 3. The nodes of the graph correspond to the 30 neurons in the population, while weighted edges indicate similarity of spike counts. The node color indicates its community based on the Louvain graph partitioning algorithm, here at resolution *γ* = 1.075. **(D)** NMI values between the community partitions of consecutive micro-epochs. A time point at which NMI *<* Θ_NMI_ (dashed line, shaded region) is denoted as a critical point (filled circles, cp1–cp4); the point at 0.6 s lies above threshold and is therefore not a critical point (open circle). See Supplemental Fig. S1.

#### Microscale: locating candidate transitions

The recording is first segmented into consecutive intervals of fixed duration *T*, here termed *micro-epochs* (Fig. 1B). For each micro-epoch, we construct a functional network in which nodes correspond to recorded neurons and weighted edges quantify the similarity between pairs of neurons in spike count over that interval (Methods). Fig. 1C illustrates the network derived from the third micro-epoch in the raster shown in panel B. Although the graph is fully connected, edge weights vary substantially across neuron pairs.

Each network is then partitioned into communities using the Louvain algorithm, which assigns nodes to communities by maximizing graph modularity^32,33^. Node colors in Fig. 1C denote the inferred communities, and spikes in panel B are colored accordingly: the blue community comprises neurons with the highest firing rates, followed by the green, orange, and red communities.

Importantly, it is the community organization, rather than firing rates per se, that operationally defines the instantaneous ensemble configuration. A transition between network states is therefore expected to manifest as a modification of the underlying community structure. We quantify the similarity between the community partitions of two successive micro-epochs using the normalized mutual information (NMI), which equals 0 when the partitions share no common structure and equals 1 when they are identical (Methods). Time points at which the NMI between consecutive micro-epochs falls below a threshold Θ_NMI_ are designated as *critical points* (Fig. 1D). The threshold Θ_NMI_ is determined in a data-driven manner rather than being manually specified. Specifically, we model the empirical distribution of NMI values using a two-component Gaussian mixture model and define *θ*_NMI_ as the value at which the two fitted components are equally likely (Methods, Supplemental Fig. S1B). For unimodal NMI distributions, this procedure yields a threshold close to the overall mean; in contrast, for bimodal distributions the resulting threshold can differ substantially from the global mean. The Louvain community-detection algorithm includes a resolution parameter *γ*, where larger values typically yield partitions with a greater number of communities in the NetworkX implementation used in this study^34^. To avoid reliance on a single resolution choice, we repeat the analysis over a range of *γ* values. For each *γ*, we compute the corresponding NMI time series, estimate Θ_NMI_, and thereby identify a set of critical points. The union of critical points across all resolutions is then propagated to the mesoscale analysis.

#### Mesoscale: determining which intervals correspond to the same state

A critical point indicates a change in community structure between two successive micro-epochs. However, a change observed over such a short interval may reflect a transient (and not relevant) fluctuation rather than a genuine transition. Therefore, the mesoscale analysis reevaluates each candidate critical point over longer temporal extents and concurrently determines which of the resulting intervals should be interpreted as manifestations of the same underlying state (Fig. 2). Critical points partition the recording into variable-length intervals delimited by consecutive critical points, rather than into fixed-duration windows (Fig. 2A). We term the activity within each such interval a *proto-state*, denoted *S*_*j*_, representing a provisional state candidate that may or may not constitute a distinct state upon subsequent aggregation. For each proto-state, a functional network is constructed using data from the full interval, and community structure is then estimated by applying the Louvain algorithm as in the previous step (Methods).

**Figure 2:**
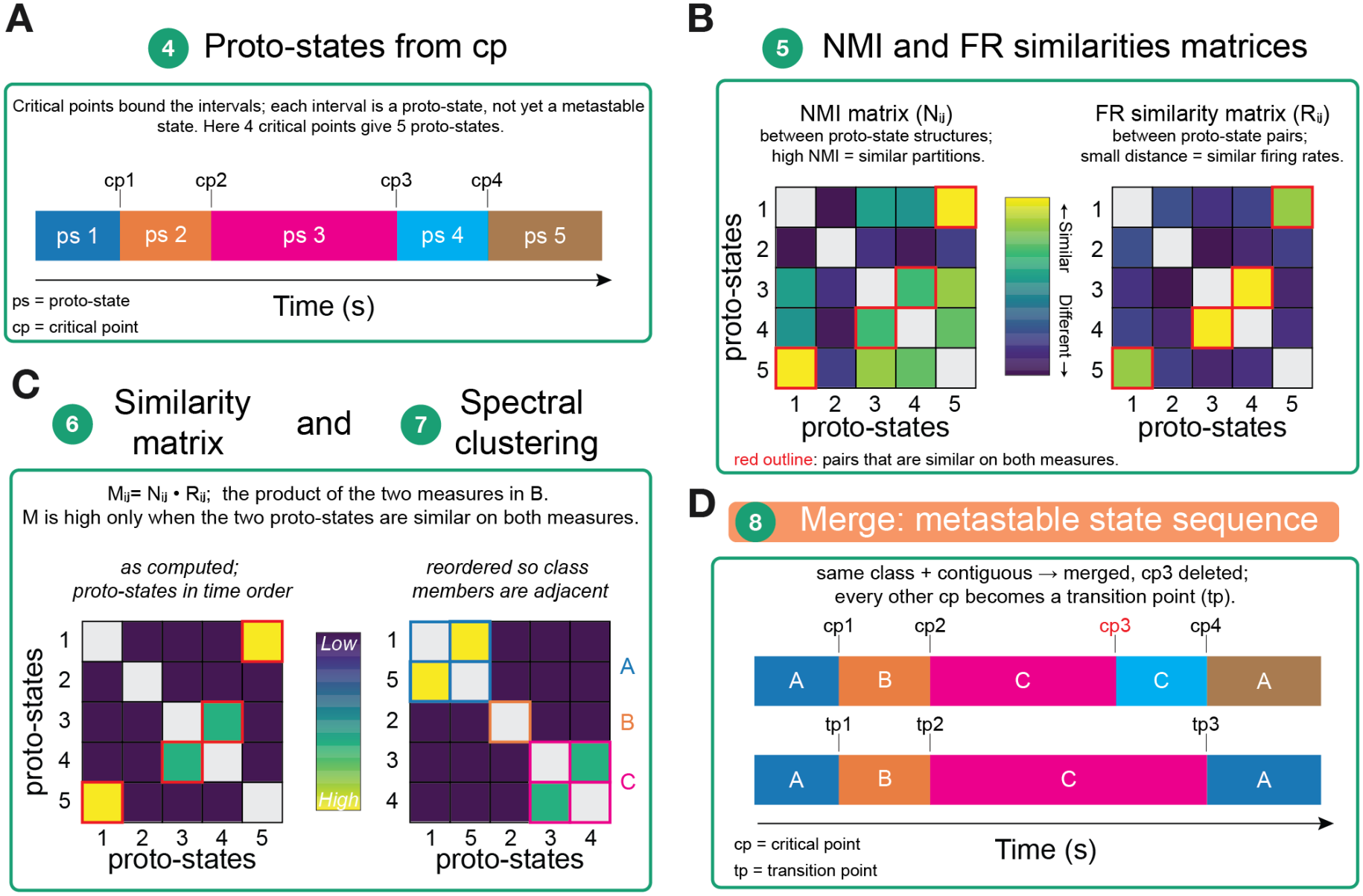
The mesoscale analysis. The steps are illustrated with the example of Fig. 1. **(A)** The critical points returned by the microscale analysis bound consecutive intervals of the recording, and each interval is a proto-state (ps in the figure, *S*_*j*_ in the text): a provisional state that is not yet a metastable state. Here the four critical points of Fig. 1D give five proto-states. **(B)** Pairwise comparison of the five proto-states on the two measures: the NMI matrix **N** (left), which compares their community structures, and the firing rate similarity matrix **R** (right), which compares their rate vectors. Both are scaled so that values near 1 (yellow) indicate similar proto-states and values near 0 (dark) dissimilar ones (Methods). Red outlines mark the pairs that are similar on both measures. **(C)** The mesoscale similarity matrix **M**, the elementwise product *M*_*ij*_ = *N*_*ij*_*R*_*ij*_, which is high only when two proto-states are similar on both measures. On the left the proto-states are in the order in which they occur in time. On the right, rows and columns have been re-ordered to illustrate similar proto-states that are put into the same class based on spectral partitioning of the similarity graph. In this case, *S*_1_ and *S*_5_ are grouped into state class A and *S*_3_ and *S*_4_ into state class C, while *S*_2_ is similar to none of the others and forms class B on its own. **(D)** Since *S*_3_ and *S*_4_ are in the same state class and consecutive, they are merged together and the critical point between them (cp3) is removed. The remaining critical points are the transition points (tp) of the final metastable state sequence, here A B C A.

Pairs of proto-states are evaluated using two complementary and statistically independent criteria. First, we quantify similarity in ensemble organization by computing the normalized mutual information (NMI) between their community partitions, used in the matrix **N**. Second, we assess similarity in firing statistics by summarizing each proto-state with a vector of neuronal firing rates and computing pairwise distances between these vectors; the distances are rescaled to lie between 0 and 1 and used in the matrix **R** (Methods). Both measures are illustrated for the example data set in Fig. 2B.

Neither metric is individually sufficient to characterize proto-state correspondence. Specifically, two intervals may exhibit an identical community structure while differing in their overall rate, or may display comparable rates under distinct community configurations. We therefore define a composite *similarity score* by combining the two quantities as a product:

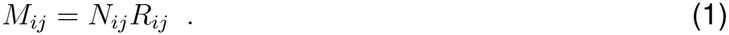

Such a definition yields values close to 1 only when two proto-states are similar with respect to both metrics, and values close to 0 otherwise. The resulting scores constitute a *mesoscale similarity matrix* **M** (Fig. 2C), which we interpret as the adjacency matrix of a weighted graph in which nodes represent proto-states.

Graph partitioning was used to cluster proto-states into communities, with each community defining a *state class*. We employed a hybrid approach combining spectral partitioning with modularity maximization; this procedure simultaneously infers the number of communities, and therefore the number of states, without requiring it to be specified *a priori* (Methods). Subsequently, when two consecutive proto-states were assigned to the same class, the intervening critical point was discarded and the segments were merged. The remaining critical points define the *transition points* of the final state sequence (Fig. 2D).

#### *NeuroSeq* macroscale analysis

The output of the mesoscale analysis is an ordered sequence of discrete state classes. Macroscale analysis then interrogates this sequence to identify metastable states associated with stimulus presentation or specific behavioral phenotypes. Unlike the preceding stages, the macroscale is not prescribed by the method: it requires external information about the experiment, and what is computed from the sequence follows from the question being asked. This can be implemented in multiple ways, including quantifying the empirical frequency of each state class under different experimental conditions (e.g., comparing responses to two distinct stimuli). Alternatively, one may construct directed state-transition graphs from the observed sequence and evaluate or compare graph-theoretic and dynamical properties across time windows or experimental manipulations. An illustrative example of the proposed macroscale analysis is provided in the final section of the Results, where *NeuroSeq* is applied to recordings from gustatory cortex.

The evaluation of state-sequence inference requires data for which the latent state identities and transition times are known exactly. We therefore generated synthetic spike trains from the Markov-modulated Poisson process of Li and La Camera ^26^ (Methods), which yields metastable sequences with recurrent states, as expected of attractor-based accounts in which a network revisits the same configurations^8,24^. We applied *NeuroSeq* to these continuous recordings and compared inferred state sequences to the known ground truth.

### Evaluation against ground truth

As a widely used point of reference for spike-train state inference, we also evaluated two Poisson-HMM baselines (PHMM and sticky PHMM) on the same datasets. We further emphasize that this comparison is intended to contextualize performance relative to the current standard approach, not to claim that HMMs are tailored to the long, continuous regime that *NeuroSeq* targets. To make the baselines as favorable as feasible, both PHMM variants were provided the true state count used to generate each dataset (Methods), thereby separating inference accuracy from model-order selection. Because *NeuroSeq* is designed for continuous recordings rather than repeated trials, each replicate was generated as a single independent realization and all three methods were applied to it in full; accordingly, the PHMMs were fitted without the pooled repeated presentations from which their emission parameters are often estimated^26^.

Figure 3 presents two representative examples drawn from an ensemble of 30 synthetic neurons: a 10-state trajectory over 25 s and a 20-state trajectory over 60 s, with asterisks indicating recurrent states. The *NeuroSeq* reconstructions exhibit close correspondence with the ground-truth sequences. In contrast, the two PHMM fits show agreement with the ground truth over extended epochs but are intermittently interrupted by bouts of rapid state switching; these switching episodes are more prevalent in the 20-state example. This pattern is further quantified by the agreement bars beneath each trajectory: for *NeuroSeq*, the discrepancies are brief and occur predominantly near the transition boundaries, whereas both PHMM variants display prolonged intervals of mismatch. Posterior probability traces for the two PHMM fits are reported in Supplemental Fig. S2, and the analogous comparison using larger ensembles is provided in Supplemental Fig. S3.

**Figure 3:**
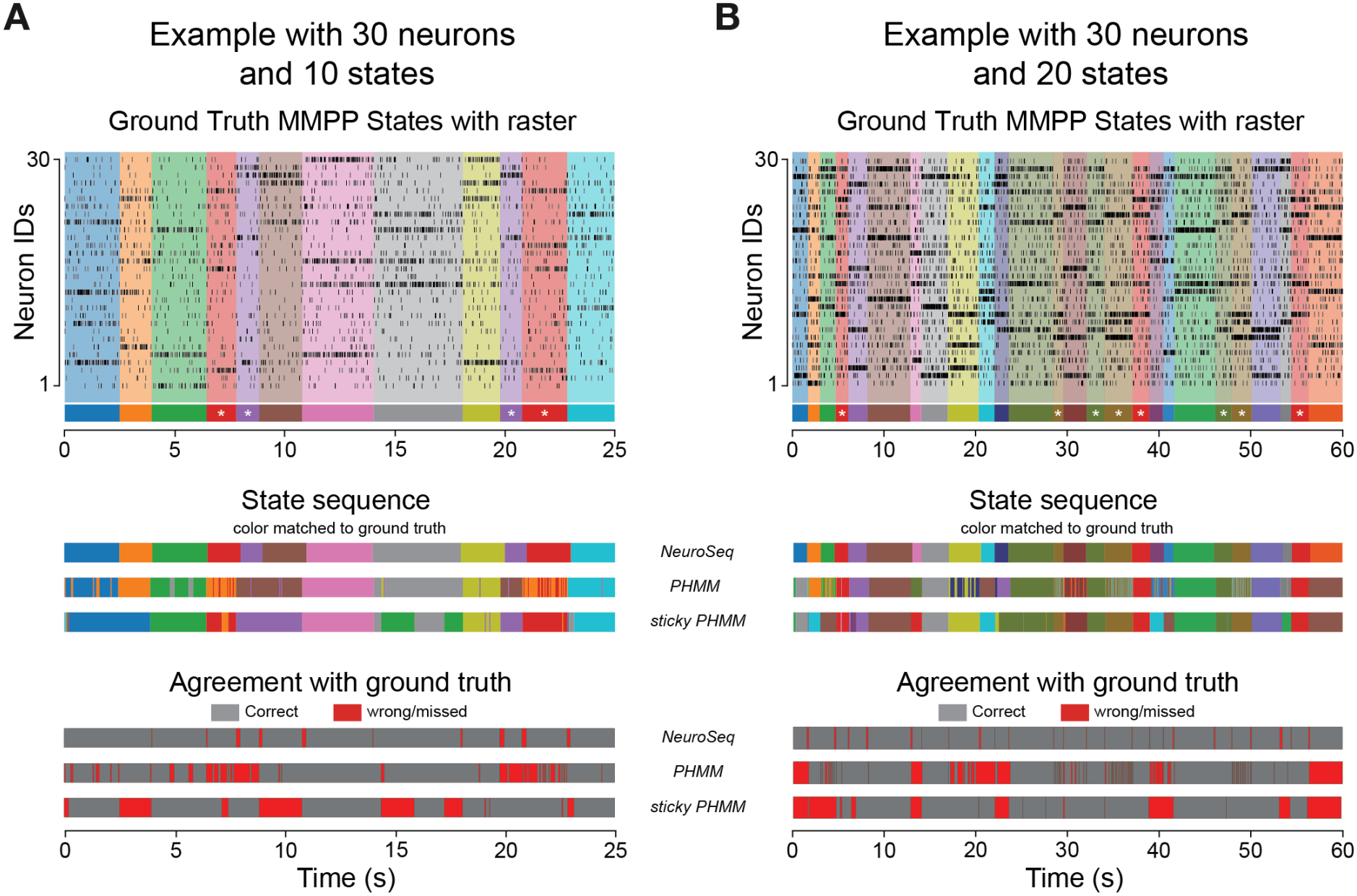
*NeuroSeq* recovers the ground truth state sequence in synthetic data. **(A)** Ground truth raster data for 30 neurons, generated with the MMPP algorithm and containing 10 states; the full 25 s recording is shown. Asterisks beneath the raster mark states that occur more than once in the sequence. Immediately below this are the state sequences generated by *NeuroSeq* (with *T* = 500 ms), standard PHMM, and sticky PHMM, each color matched to the ground truth states. Both PHMMs were given the true number of states (Methods). The bottom bars indicate agreement of each inferred sequence with the ground truth; gray indicates agreement and red indicates disagreement. **(B)** Performance with a ground truth sequence of 20 states, over the full 60 s recording. See Supplemental Fig. S2 and Supplemental Fig. S3.

### *NeuroSeq* recovers the number and the timing of state transitions

For quantitative evaluation, we generated 10 independent replicates under three regimes (30 neurons; 10, 20, or 30 latent states), simulated for 25, 60, and 120 s, respectively, and analyzed each replicate as a single continuous recording. Because the generating sequence is known, the true number of transitions is determined exactly for each regime (11, 25, and 34).

*NeuroSeq* recovered transition counts close to ground truth (Fig. 4A–B), with median estimates of 11, 27.5, and 38 transitions (absolute errors: 1.0, 2.5, and 4.0). In the same setting, the PHMM baselines tended to infer substantially more transitions (standard PHMM medians: 46, 153, 303; sticky PHMM medians: 22, 62.5, 76.5). Differences across methods were significant in each regime (Friedman test, *χ*^2^(2) = 20.0, *p* = 4.5 *×* 10^*−*5^, *n* = 10 replicates); post hoc Wilcoxon signed-rank tests with Holm correction supported lower transition-count error for

**Figure 4:**
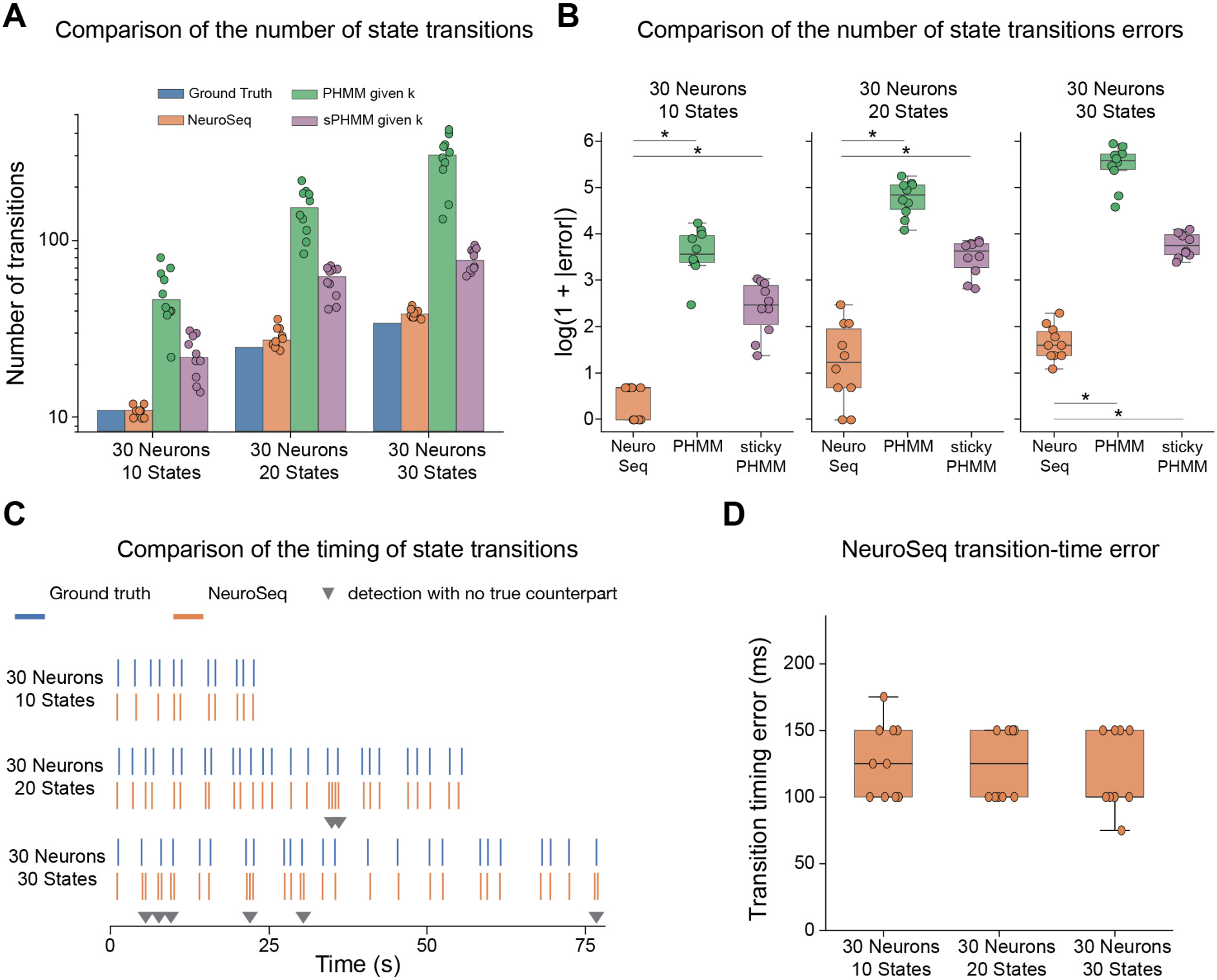
Performance using ground truth data with 10, 20, or 30 states. Recordings comprised 30 synthetic neurons and lasted 25, 60, and 120 s, respectively; in each case, each data point represents one of 10 different state sequences. **(A)** Comparison of the number of state transitions in the ground truth, *NeuroSeq*, standard PHMM, and sticky PHMM. For the PHMM methods, the number of Markov states is set at 10, 20 or 30. **(B)** The difference in the number of state transitions between one of the three analysis techniques and the ground truth sequence. **(C)** Three examples of the timing of state transitions for the ground truth data and the *NeuroSeq* state sequences. **(D)** Quantification of timing errors in *NeuroSeq* state changes compared with ground truth data. See Supplemental Fig. S4.

*NeuroSeq* relative to either PHMM variant (all *p ≤* 0.012). To assess event-wise correspondence, we matched inferred and true transitions. Across conditions, *NeuroSeq* missed fewer than 6% of ground-truth transitions (5.5%, 1.6%, and 2.4%), whereas 3.7%–14.0% of detected transitions had no ground-truth counterpart, accounting for the modest over-detection.

Temporal accuracy was quantified as the absolute deviation between each matched inferred transition time and its ground-truth counterpart (Fig. 4C–D). Median timing errors were 125, 150, and 100 ms, and more than 93% of transitions fell within 250 ms of the true time in all regimes. As expected, these errors are bounded by the micro-epoch discretization of *NeuroSeq* (*T* = 500 ms): with MMPP simulation transitions placed on a 50 ms grid, assignment to the nearest micro-epoch boundary implies a worst-case error of 250 ms and an expected mean of 125 ms. Mean errors (130.8, 137.0, and 127.7 ms) were consistent with this bound and did not vary with state number (Kruskal–Wallis test on per-replicate median errors, *H* = 0.75, *p* = 0.69). When ensemble size was increased together with state number (40/10, 80/20, and 120/30 neurons/states; 60, 60, and 120 s), performance remained stable (Supplemental Fig. S4): *NeuroSeq* returned median transition counts of 11, 22, and 33 (true: 11, 22, and 34), missed transitions remained below 3.5%, unmatched detections below 2.5%, and the median timing error remained 100 ms.

### *NeuroSeq* recovery of state identities

A proper evaluation of metastable dynamics requires not only detecting inter-state transitions but also accurately identifying and characterizing the underlying states. We therefore quantified *state recovery* by measuring, for each ground-truth state, what fraction of its dwell time was assigned the correct label by a given method, and then averaging this quantity across states within each replicate to obtain a single *state recovery probability* (n = 10 replicates; see Methods for details).

Because inferred labels are arbitrary up to permutation, we first aligned inferred states to the MMPP ground truth via a one-to-one assignment. Specifically, for every pair of (true state, inferred state) we computed the root-mean-square error (RMSE) between their population firing-rate vectors, yielding a cost matrix; we then used the Hungarian algorithm^35^ to find the assignment that minimized the total RMSE across matched pairs. After this alignment, recovery probability was defined occurrence-wise as the fraction of each true MMPP occurrence (dwell interval) that was occupied by its matched inferred state. We averaged these fractions across occurrences of the same true state, and then averaged equally across all distinct true states to obtain one replicate-level recovery score per method. We quantified this metric under the same three conditions described above (recordings of 30 neurons with 10, 20, or 30 states), as well as conditions in which ensemble size was increased concomitantly with the number of states (Fig. 5). Consistent with the preceding analyses, both PHMMs were supplied with the true number of states.

**Figure 5:**
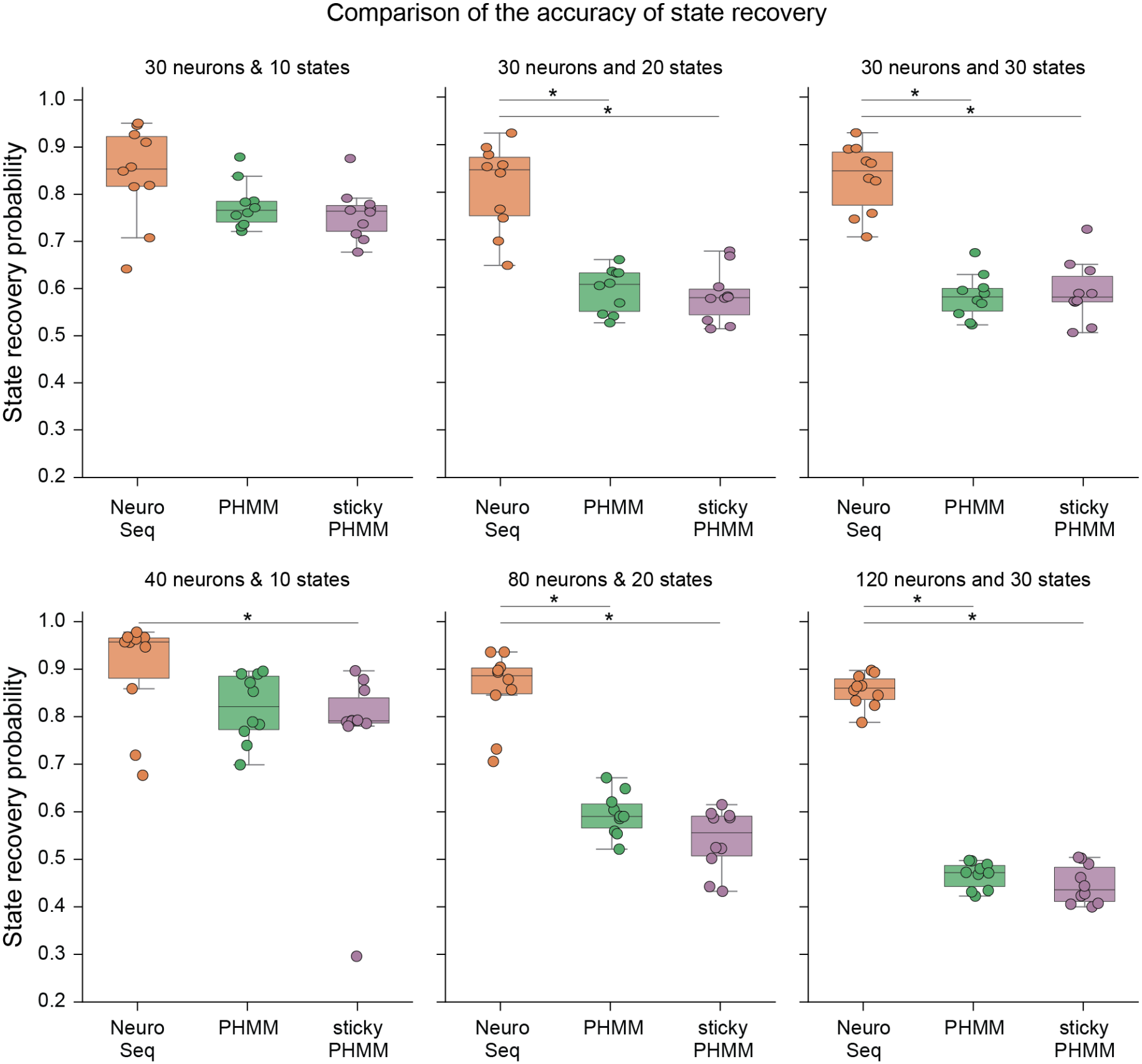
State identity recovery in synthetic data with known ground truth. For each ground-truth state, we computed the proportion of the state’s total duration that was assigned the correct label by the indicated method, and then averaged this quantity across states within each replicate. Each point corresponds to one of 10 replicates. Top row: 30 neurons with 10, 20, or 30 distinct states. Bottom row: ensemble size and the number of states were increased in tandem. Both PHMM variants were provided the true number of states. Boxes indicate the median and interquartile range (IQR), with whiskers extending to 1.5×IQR. Asterisks indicate *p <* 0.05 (Wilcoxon signed-rank test with Holm correction within each condition; Methods). See Supplemental Fig. S5 and Supplemental Fig. S6.

*NeuroSeq* recovered state identities with high accuracy that was largely invariant to the number of states (medians: 0.853, 0.852, and 0.850 in the 30-neuron conditions; and 0.958, 0.887, and 0.861 as both ensemble size and state number increased). By contrast, both PHMM variants showed a monotonic reduction in accuracy with increasing state number. Specifically, in the 30-neuron conditions, accuracy declined from 0.766 to 0.5824 for the standard PHMM and from 0.764 to 0.5818 for the sticky variant; in the largest ensemble, performance decreased further to 0.473 and 0.437, respectively. Consequently, the effect size of the performance differences between methods depended on the number of states. For 10 states with 30 neurons, no significant differences among the three methods were detected (Friedman test, *χ*^2^(2) = 3.20, *p* = 0.20, *n* = 10 replicates). For 10 states with 40 neurons, *NeuroSeq* outperformed only the sticky variant (Holm-corrected *p* = 0.041), but not the standard PHMM (*p* = 0.17). In contrast, for each of the four conditions with *≥* 20 states, *NeuroSeq* achieved significantly higher accuracy than both PHMM variants (Friedman test, all *p ≤* 0.0006; post hoc Wilcoxon signed-rank tests with Holm correction across the three within-condition pairwise comparisons, all *p* = 0.006). This state-dependent pattern is expected rather than anomalous: when the number of states is small, each state occupies a substantial fraction of the recording, so generative models have relatively few parameters to estimate from comparatively abundant data per state. *NeuroSeq* by design, targets the complementary regime in which recordings are long and continuous, ensembles are large, and the number of states is unknown and potentially large.

For context, the PHMM above were evaluated in an intentionally favorable setting in which the true number of latent states was provided, an assumption that is typically unavailable in empirical applications. Accordingly, in Supplementary Fig. S5, we repeated the 30-neuron, 30-state condition while selecting the number of states using the Bayesian Information Criterion (BIC), consistent with the standard model-selection procedures for typical HMMs; here, the unit of analysis is the individual ground-truth state (*n* = 30) rather than the simulation replicate. Under this model-selection regime, both PHMM variants exhibited additional decreases in state-recovery accuracy when required to infer the number of states (standard PHMM, median 0.582 to 0.500, Holm-corrected *p* = 0.005; sticky PHMM, 0.597 to 0.399, *p* = 2.2 *×* 10^*−*5^).

By contrast, *NeuroSeq* remained the most accurate of the five fitted models (median 0.836; all Holm-corrected *p ≤*1.8 *×*10^*−*5^). The same figure also evaluates the reproducibility of state assignments, operationalized as the across-run standard deviation of each state’s recovery probability. This variability was approximately twofold higher for each PHMM fit than for *NeuroSeq* (medians 0.454 to 0.512 vs. 0.301; all Holm-corrected *p≤* 3.6 *×*10^*−*4^), consistent with substantial between-run instability in PHMM state assignments even when applied to identical datasets.

Model selection also constitutes a major computational burden in HMM-based analyses. Specifically, fitting a PHMM across a range of candidate state numbers required several hours for longer state sequences and exhibited a marked increase in runtime with increasing numbers of states. In contrast, *NeuroSeq*, which jointly infers the number of states within the modeling framework, yielded runtimes that were negligible on the same scale (Supplementary Fig. S6).

### *NeuroSeq* applied to a continuous recording from gustatory cortex

Having validated *NeuroSeq* against ground truth, we applied it to experimental data from gustatory cortex (GC), where metastable state dynamics have been characterized most extensively, and almost exclusively, using HMMs^6,17,22,24,30^. Sixteen neurons were recorded simultaneously in a head-fixed mouse performing a lick-triggered tasting task. On each trial, the first lick triggered delivery of a 3 *µ*l droplet of sucrose (0.1 M), NaCl (0.05 M), citric acid (0.01 M), or quinine (0.001 M); each tastant was presented 20 times over a 1475 s session (Fig. 6A,B). We analyzed the entire recording as a single continuous time series using micro-epoch time window *T* = 500 ms and the same sweep of Louvain resolutions used previously (Methods). Crucially, the state-sequence estimation had no access to stimulus identity or timing; lick and delivery times were introduced only after the state sequence was inferred (Fig. 1A, step 9). What is shown here is nonetheless limited in scope: these data come from a single *≈* 25 min session in one animal.

**Figure 6:**
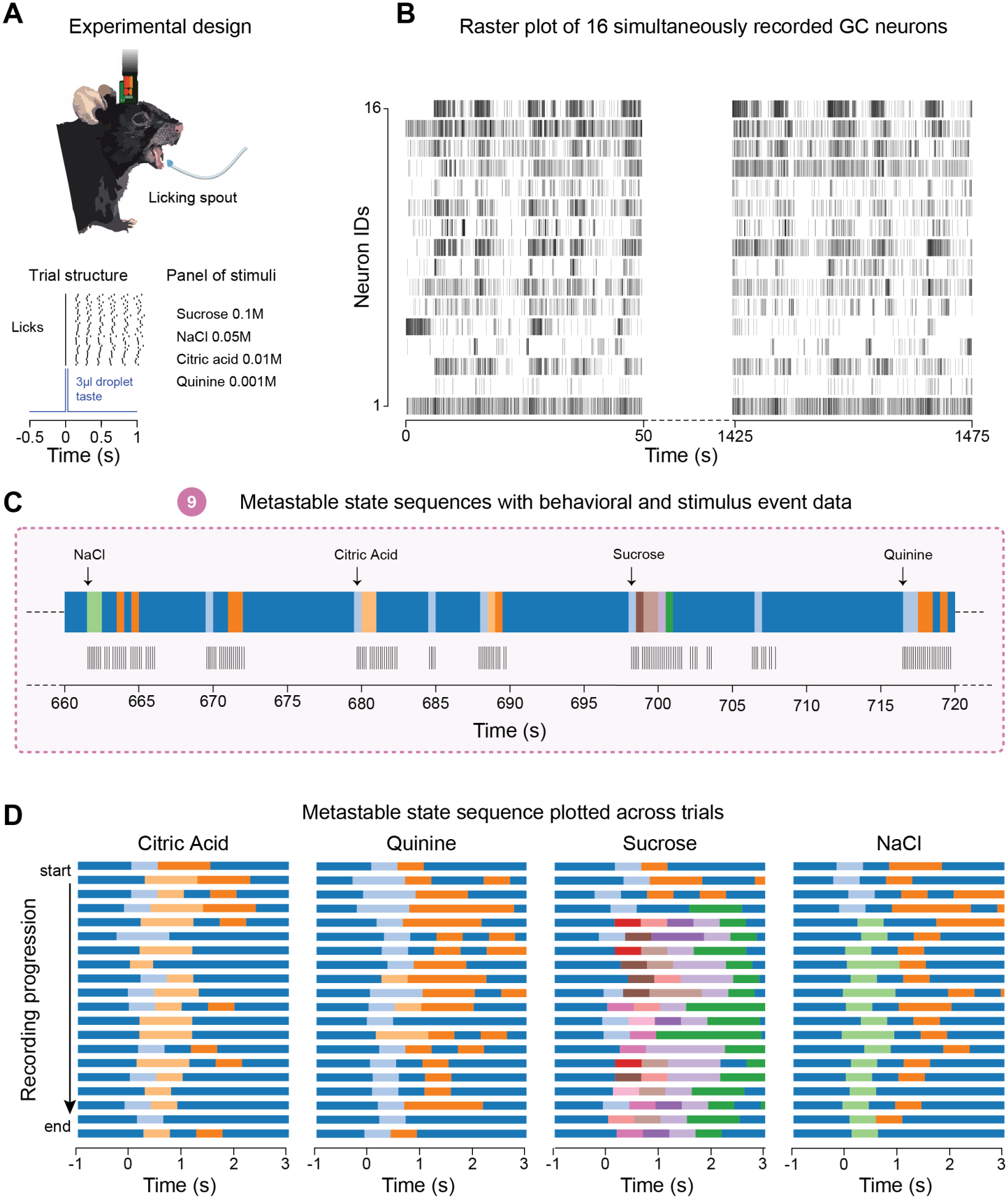
*NeuroSeq* applied to a continuous recording from gustatory cortex. **(A)** Experimental design. A head-fixed mouse licked at a spout, and 3 *µ*l droplets of sucrose (0.1 M), NaCl (0.05 M), citric acid (0.01 M), or quinine (0.001 M) were delivered 20 times each. **(B)** Raster plot of 16 simultaneously recorded GC neurons. The first and the last 50 s of the 1475 s session are shown; the intervening period is omitted. **(C)** Macroscale output (step 9 in Fig. 1A): a 60 s excerpt of the metastable state sequence inferred by *NeuroSeq*, with the licks recorded over the same interval below it and the delivery times of four tastants marked above. **(D)** The same sequence realigned to each delivery, from 1 s before to 3 s after, one row per trial, ordered from the beginning to the end of the recording and shown separately for each tastant. Colors denote state classes and are common to C and D. See Supplemental Fig. S7.

The inferred sequence was dominated by a single state class occupying 85% of the session. The remaining 15% comprised transitions into the other 13 recovered classes (14 total, inferred rather than specified). Despite the absence of trial timing information, these transitions clustered around deliveries: 56% of the time spent outside the dominant state fell within 3 s of a delivery, although this window comprised only 16% of the session. Figure 6C shows a 60 s excerpt in which departures from the dominant state align with the delivery/licking epoch (delivery was triggered by the first lick) and the associated licking bouts. At this descriptive level, timing alone cannot separate delivery-evoked and lick-related contributions: transitions are time-locked to the composite delivery-plus-evoked-licking event. However, differences in the identities and trajectories of the inferred states across conditions can still dissociate stimulus-related dynamics from behaviorally matched licking, as shown below.

Because the inferred sequence spans the full session, it can be realigned post hoc to any event. Figure 6D segments the sequence into delivery-centered epochs and orders them chronologically. Without imposing an explicit trial structure, the recovered dynamics nonetheless show clear stimulus-related organization: the dominant state gives way around lick-triggered delivery, and the ensuing trajectories differ by tastant, with sucrose eliciting a richer multistate progression than citric acid, quinine, or NaCl. The sequences also evolve across the session: early presentations begin from a similar configuration, and tastant-specific patterns emerge progressively with exposure. This within-session refinement is consistent with previous reports using HMMs, in which it is most prominent upon first exposure to a novel tastant, but can persist in attenuated form after familiarization^36^, as was the case here.

Two features of this analysis follow directly from the method design. First, the state repertoire was learned once from the entire session and then applied unchanged across all four tastants, eliminating any need to match states across separately fitted models. Second, the delivery-locked organization in Fig. 6D was recovered without providing trial times.

With a single session-wide sequence in hand, any measured variable can be related to it after the fact; licking provides one example. The dominant state corresponds to not licking: licks occurred at 1.65 Hz during this state, versus 5.4–8.0 Hz in the remaining classes (close to the within-bout rate of 7.5 Hz), despite lick times never entering the inference. Importantly, sucrose’s richer trajectory was not explained by licking. Consistent with the experimental design (the animal was familiar with these tastants before recording and the concentrations tested were not strongly aversive), sucrose, citric acid, and quinine were consumed indistinguishably (in-bout rate 7.1–7.4 Hz; similar bout duration and licks per bout). Yet sucrose recruited more state classes per trial (median 5 vs. 3; *p* = 5 *×* 10^*−*10^, Mann–Whitney), and the number of licks in a trial did not predict the number of classes (Spearman *ρ* = 0.15, *p* = 0.18). Licking behavior remained stable throughout the session for each tastant, as assessed by lick rate, bout duration, and bout size; consequently, the progressive changes shown in Fig. 6D cannot be attributed to concomitant alterations in overt behavior. Consistent with this interpretation, tastant identity was decodable from single-trial state-occupancy patterns: a leave-one-out nearest-centroid classifier correctly assigned 81% of trials to the appropriate tastant (chance level 25%, *p <* 0.001 by permutation testing), and achieved 82% accuracy when sucrose trials were excluded (chance level 33%). In contrast, applying the same classifier to the licking metrics yielded substantially lower performance (33% and 47%; Supplementary Fig. S7). Misclassifications were concentrated predominantly within the first several trials for each tastant, consistent with the gradual emergence of tastant-specific sequences described above.

Overall, this illustrates how multiple covariates (licking, tastant identity, and trial order) can be analyzed against the same inferred state sequence without additional model fits.

Finally, to test whether *NeuroSeq* generalizes beyond gustatory cortex and to larger ensembles, we applied it unchanged to a publicly available Neuropixels dataset with simultaneous recordings from primary visual cortex (55 neurons) and dentate gyrus (62 neurons) during visual stimulation^31^. We analyzed each region independently as a single continuous time series, using the same parameters as above; *NeuroSeq* identified 2 state classes in visual cortex and 8 in dentate gyrus (Supplementary Fig. S8). Despite being inferred without access to stimulus or behavioral variables, the inferred state sequences related differently to the recorded covariates: departures from the dominant visual-cortex state were concentrated during high-contrast gratings, whereas dentate-gyrus state transitions co-varied with running speed and pupil area and showed little contrast dependence.

## Discussion

*NeuroSeq* is a multiscale, functional-network framework for inferring metastable neural state sequences from continuous spike-train recordings without fitting an explicit generative model of spiking. Across synthetic datasets with known ground truth, *NeuroSeq* recovered transition counts to within a few transitions, localized transition times with an error bounded by the user-chosen micro-epoch duration *T*, and assigned state identities accurately, with performance that remained stable as the number of states increased (Figs. 4–5). In a continuous gustatory cortex recording, *NeuroSeq* inferred a single session-wide state repertoire that could be aligned post hoc to deliveries and used to relate state trajectories to tastant identity and behavior (Fig. 6 and Supplementory Fig. S7).

A practical advantage of *NeuroSeq* for continuous recordings is that it infers a single repertoire of state classes from the entire session, which can then be interrogated under multiple experimental labels without refitting the model. In the GC example, the same inferred state classes were used to compare delivery-aligned trajectories across tastants and across trial order (Fig. 6D), avoiding the state-correspondence problem that arises when separate models are fit to different conditions and must later be aligned for comparison^6,26,36^. This “infer once, analyze many ways” property makes it straightforward to relate the same state sequence to diverse covariates such as tastant identity, licking, and within-session changes in dynamics.

The temporal resolution of *NeuroSeq* is a user-controlled analysis choice. The micro-epoch duration *T* sets the timescale over which functional networks are constructed and therefore bounds how precisely transitions can be localized (Fig. 4D). In our benchmarks with *T* = 500 ms, mean transition-time errors were close to the value expected from assigning each transition to the nearest micro-epoch boundary, indicating that timing accuracy is largely determined by *T* rather than by an additional latent-timescale parameter. A natural future modification is to allow *T* to vary over time (adaptive *T*) or to refine transition neighborhoods by reanalyzing them with shorter windows after an initial coarse pass.

The remaining analysis settings primarily trade sensitivity for robustness. Varying the Louvain resolution *γ* ^32,33^ and selecting critical points via Θ_NMI_ (Methods) controls how readily short-lived fluctuations are promoted to candidate transitions versus absorbed into longer-lived states. In the ground-truth benchmarks this trade-off manifested as modest over-detection (unmatched detections), which decreased when ensemble size increased with the number of states. Practically, users can treat *T* as the main dial for temporal granularity and use the other parameters to tune how conservative the pipeline is about accepting brief state excursions.

These results are best read as a statement about regimes. HMMs are well suited to designs with repeated, stimulus-locked trials in which a relatively small set of states recurs frequently enough for emission and transition parameters to be estimated reliably^6,25,26^. *NeuroSeq* targets the complementary regime: long, continuous recordings without repeated condition blocks, where the number of distinct states is unknown and can be large. Because *NeuroSeq* defines states through community structure in functional networks, it requires enough simultaneously recorded neurons for that structure to be resolved; characterizing minimal ensemble-size requirements, and how they depend on firing-rate heterogeneity and recording duration, remains an important direction for future work.

In the gustatory cortex example, the inferred state sequence predicted experimental and behavioral variables that were withheld from inference. Without access to trial timing or stimulus identity, departures from the dominant state nonetheless concentrated following delivery, and within-trial state-occupancy patterns carried substantial tastant information (Supplementary Fig. S7). This supports the interpretation that the recovered states capture behaviorally relevant reconfigurations of ensemble organization, consistent with prior evidence linking abrupt GC state transitions to orofacial actions^22,30^ and with circuit models in which dwell-and-switch dynamics emerge from clustered connectivity^9,24^. A similar pattern held outside gustatory cortex: in simultaneously recorded primary visual cortex and dentate gyrus, independently inferred state classes covaried with variables withheld from inference, with grating contrast in the former and running speed and pupil area in the latter (Supplementary Fig. S8).

NeuroSeq yields a hard segmentation and a discrete sequence of state labels, rather than posterior state probabilities as in generative latent-state models; as a consequence, the current implementation does not inherently report per-timepoint confidence for each state. Uncertainty can instead be assessed through stability diagnostics (e.g., sensitivity to analysis settings such as *T* and the *γ* range, repeated community detection runs, or subsampling-based robustness of inferred transitions and state assignments), which we view as an important direction for future work and for integration into the GUI. In addition, our synthetic benchmarks draw ground truth from a Markov-modulated Poisson process, which captures metastable switching but does not span the full range of non-Poisson spiking statistics observed in vivo. The experimental applications are complementary in this respect: spiking in gustatory cortex, visual cortex, and dentate gyrus carries the refractoriness, bursting, and shared variability of real circuits; however, in these data the true state sequence is unknown. Generators that combine realistic emission statistics with a known state sequence would therefore test generality most directly. Finally, our experimental demonstrations comprise a single gustatory cortex session and one publicly available recording from two further regions; broader empirical validation across animals, sessions, and brain areas remains a priority as additional datasets are analyzed.

Looking forward, the same pipeline can be applied to multi-region recordings^23^ by treating neurons across areas as nodes in a single graph, so that states reflect cross-regional community structure and transitions index its reorganization. In addition, the open-source *NeuroSeq* GUI will make it straightforward to explore analysis choices (including adaptive and/or multi-resolution *T* strategies) and to support interactive refinement of candidate transitions while retaining explicit acceptance criteria. Together, these features position *NeuroSeq* as a practical tool for extracting session-wide, comparable state repertoires from modern large-scale recordings and for relating them post hoc to diverse covariates without repeated refitting.

## Methods

### Functional networks within a micro-epoch

In the functional network constructed for each micro-epoch, the edge weight between nodes *i* and *j* is defined as a function of the respective spike counts observed during that micro-epoch, denoted *c*_*i*_ and *c*_*j*_:

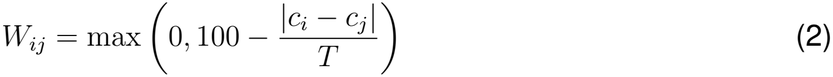

where *T* denotes the micro-epoch duration (s). This definition imposes a linear penalization proportional to the absolute difference in spike counts. The constant 100 was chosen to be sufficiently large such that *W*_*ij*_ is typically nonzero. For the example shown in Fig. 1, *T* = 0.2 s. We emphasize that *W*_*ij*_ is a functional affinity measure, not an estimate of anatomical connectivity. This construction is intended to capture rate-based co-modulation on the timescale set by *T*, which is well matched to metastable states that persist for hundreds of milliseconds. It is not designed to capture fine spike-timing synchrony, which would require alternative edge definitions.

### Louvain resolution

The Louvain graph-partitioning algorithm infers community structure by maximizing modularity and achieves computational efficiency through iterative coarse graining^32,33^. This approach includes a resolution parameter, *γ*, which is often fixed at the default value *γ* = 1. In the NetworkX implementation used in this study^34^, larger values of *γ* generally produce finer partitions, operationalized as an increased number of detected communities. For the microscale analysis, *γ* is systematically varied from 1.07 to 1.15 in increments of Δ*γ* = 0.001 to identify critical points. For each *γ*, critical points are estimated from normalized mutual information (NMI) values computed for the spike-train ensemble across micro-epochs. Critical points obtained over the full range of sampled *γ* are then pooled, and this aggregated set is subsequently used to partition the spike-train ensemble into discrete states for the mesoscale analysis.

In the mesoscale analysis, we again apply the Louvain method to partition the functional network graphs associated with each proto-state *S*_*j*_. The resolution parameter is selected as the value of *γ* that produced the largest number of critical points in the microscale analysis. In cases of ties (i.e., when this maximum is attained by multiple *γ* values), we select the largest such *γ*.

### Selection of the microscale NMI threshold Θ_NMI_

To determine a threshold for selection of critical points in the microscale analysis we employ a two-component Gaussian mixture model to cluster the NMI values obtained over the entire recording time into those with low values and those with high values. This distribution function is

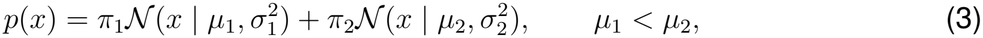

where *π*_1_, *π*_2_ *>* 0 are mixing proportions satisfying

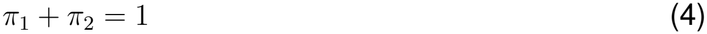

and *x ∈* [0, 1], noting that all NMI value are in this range. The lower-mean component corresponds to low-NMI values that are candidate transition points.

After estimating the parameters

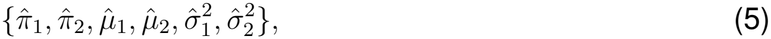

with 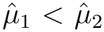, we define the threshold Θ_NMI_ by the Bayes decision boundary separating the two fitted densities:

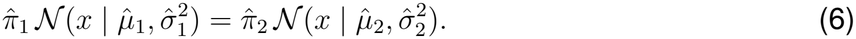

The solution gives the Gaussian-mixture threshold:

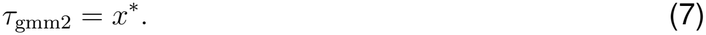

When the two variances are approximately equal,

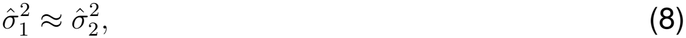

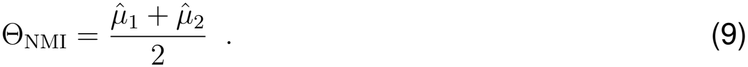

For the example in Supplementary Fig. S1B, the distribution of NMI values obtained with *γ* = 1.088 is unimodal, and the Gaussian-mixture threshold of 0.407 is close to the mean of the distribution, 0.419. The distribution obtained with *γ* = 1.135 is bimodal, and the two differ substantially: 0.910 against a mean of 0.778.

### Mesoscale similarity between proto-states

Each proto-state *S*_*j*_ is the neural activity over an epoch bounded by two consecutive critical points. The functional network of each proto-state is partitioned with the Louvain method, using the resolution *γ* selected as described above, and the partitions of proto-states *i* and *j* are compared with the NMI, giving NMI_*ij*_ *∈* [0, 1]. These are rescaled by

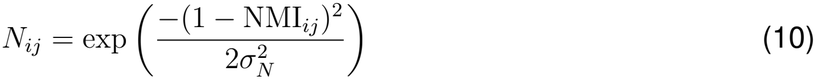

where *σ*_*N*_ is the standard deviation of the NMI values, so that *N*_*ij*_ *≈* 0 when two partitions are very different and *N*_*ij*_ *≈* 1 when they are nearly the same. The *N*_*ij*_ are the elements of a square matrix **N** whose dimension is the number of proto-states.

Firing rates are compared separately. For each proto-state *S*_*j*_ we form a *rate vector* 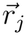 of dimension *n*, the number of neurons, whose element *r*_*j,k*_ is the spike rate of neuron *k* over epoch *j*: its spike count divided by the duration of the epoch. The root-mean-square distance between the rate vectors of *S*_*i*_ and *S*_*j*_ is

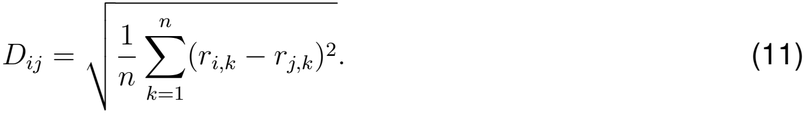

These are normalized by the largest distance, 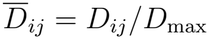, and rescaled by

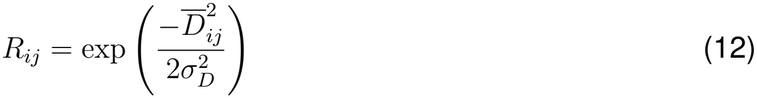

where *σ*_*D*_ is the standard deviation of the distance values, so that *R*_*ij*_ *≈* 0 when firing rates differ markedly and *R*_*ij*_ *≈* 1 when they are similar. The *R*_*ij*_ form a square matrix **R** of the same dimension as **N**.

### Partitioning of the mesoscale similarity graph

The mesoscale similarity matrix Eq. 1 is the adjacency matrix **M** for the weighted mesoscale similarity graph. We found that a combination of spectral partitioning and modularity maximization is the most effective way to partition this graph to form communities that give accurate state sequences.

This begins with the construction of a normalized graph Laplacian matrix **L** with elements defined as:

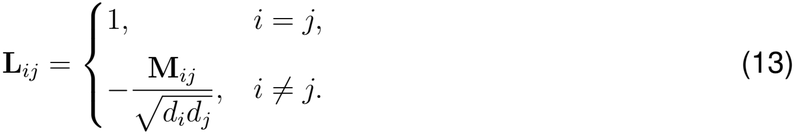

where *d*_*i*_ is the weighted degree or strength of node *i*. This matrix is positive semidefinite, so eigenvalues are non-negative. Since the similarity graph is connected, the first eigenvalue is the only 0 eigenvalue. If the eigenvalues are ordered from smallest to largest,

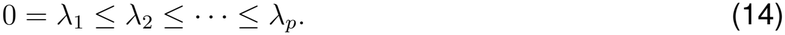

where *p* is the number of proto-states, then the difference between two successive eigenvalues *g*_*j*_ = *λ*_*j*_ *− λ*_*j−*1_ is called the *j*th spectral gap. To perform standard spectral graph partitioning one chooses the number of communities based on the largest spectral gap. For example, if *g*_4_ is the largest, then 4 communities are assumed. We have found, though, that partition modularity is often larger for spectral gaps near, but not equal to the largest. For this reason, we combine spectral partitioning with modularity maximization.

For the top min(50, *p −* 1) spectral gaps, we perform spectral partitioning on the similarity graph and in each case determine the modularity, *Q*_*k*_, defined as

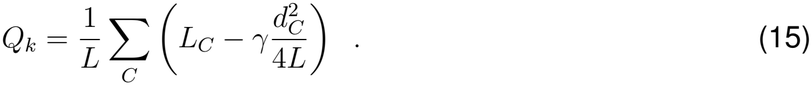

where the sum is over all communities in similarity graph *k, L* is the number of edges in the graph, *L*_*C*_ is the number of edges in community *C, d*_*C*_ is the weighted degree of the nodes in community *C*, and *γ* is the resolution. The sets of spectral gaps and modularities are normalized as follows:

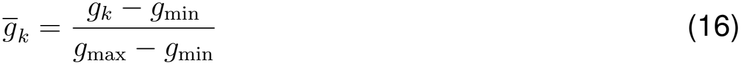

and

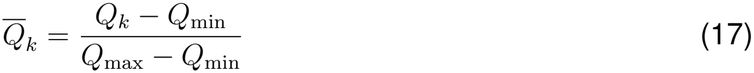

and then the normalized values are summed:

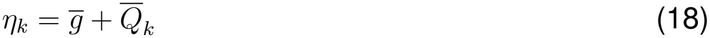

and the *k* value for which *η*_*k*_ is maximal determines the number of communities. For example, if *η*_7_ is maximal, then the graph partition with 7 communities is used and the six eigenvectors associated with the first 6 non-zero eigenvalues are used to cluster the nodes into communities. Each community is a state class.

### Markov-modulated Poisson Process (MMPP) for synthetic data generation

Synthetic spike trains were simulated using the continuous-time Markov framework introduced in^26^, termed a Markov-modulated Poisson process (MMPP), in which the latent state sequence can revisit previously occupied states. Simulations were performed under multiple configurations by varying the total simulation duration, the number of latent states, and the number of synthetic neurons, with 10 independent replicates generated per configuration.

Simulations spanned six configurations: 30 synthetic neurons with 10, 20 or 30 states over recordings of 25, 60 and 120 s, respectively; and 40, 80 or 120 neurons with 10, 20 and 30 states over recordings of 60, 60 and 120 s. Ten independent replicates were generated for each configuration, and latent state transitions were placed on a 50 ms grid.

For each state, neuron-specific firing rates *λ*_*n,s*_ were generated to induce state-dependent patterns while retaining background activity. Nominal rates ranged from 2–20 Hz: neurons not recruited in a given state were assigned a baseline of 2 Hz, two “always-active” neurons were assigned 5 Hz in all states, recruited neurons were assigned 20 Hz in their corresponding states, and a subset of neurons active in the preceding state were assigned an intermediate rate (5.5 Hz) in the subsequent state. To introduce variability, we added uniformly distributed fluctuations of up to 0.75 Hz to background rates and applied multiplicative lognormal noise with coefficient of variation 0.20, so realized rates could extend beyond the nominal 2–20 Hz range.

Spike counts were generated independently for each neuron using the Poisson emission distribution

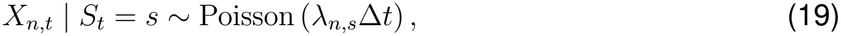

where *X*_*n,t*_ denotes the spike count of neuron *n* in time bin *t, S*_*t*_ = *s* is the hidden state, and Δ*t* = 0.05 s is the bin duration. Because the latent state sequence and the timing of its transitions are explicitly specified, the resulting spike trains provide ground-truth state labels for validating *NeuroSeq*.

### Matching inferred transitions to ground truth

Each ground-truth transition was matched to the nearest inferred transition in time, with no tolerance window. A given ground-truth transition was matched at most once; where a single inferred transition was nearest to more than one ground-truth transition, the closest pair was retained and the remaining ground-truth transitions were counted as missed. Inferred transitions not matched to any ground-truth transition were counted as detections without a ground-truth counterpart.

For each matched pair, we calculated the absolute transition timing error as

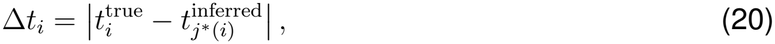

where

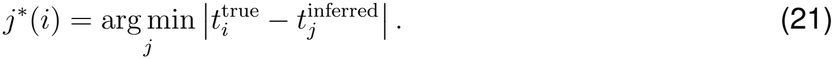

Here, 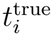 denotes the time of the *i*-th ground-truth transition, and 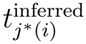 denotes the time of its nearest inferred transition.

For each replicate and method, we calculated the mean absolute transition timing error as

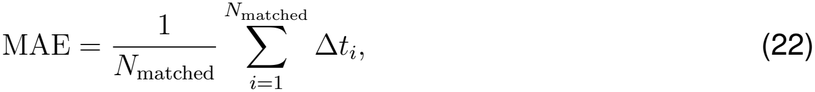

where *N*_matched_ denotes the number of ground-truth transitions with an available inferred transition. The resulting transition timing errors are reported in Fig. 4C–D.

### Poisson Hidden Markov Models (PHMM)

A hidden Markov model (HMM) provides a probabilistic framework for describing stochastic transitions among latent states governed by an underlying Markov process^25^. Although the states are not directly observable, transitions among them modulate the system’s measured outputs. In the PHMM, the observation (emission) distribution in each state is parameterized by state-specific Poisson rate parameters. In the context of neural spike-train analysis, each latent state is thus associated with a neuron-specific spike-rate distribution such that switches between hidden states induce concomitant changes in the firing rates across the recorded neural population. For a recent comprehensive discussion of HMMs and PHMMs and their application to neural spike trains, see^26^.

A known limitation of conventional HMMs is that, as the number of states increases, inferred state sequences can exhibit excessively rapid switching, often attributable to low self-transition probabilities. To mitigate this issue, a “sticky PHMM” variant for spike-train analysis was introduced, which constrains self-transition probabilities to remain above a user-specified threshold^26^. In this study, we employ both the standard PHMM and the sticky PHMM for comparison with *NeuroSeq*. The implementation of the sticky PHMM was obtained from the website https://github.com/lacameralab. Following^26^, we set the self-transition threshold to 0.8 for the sticky PHMM and to 0.0 for the standard PHMM.

A central challenge in applying HMMs is determining the appropriate number of latent states. In many settings, this model-order selection problem is addressed by fitting the model repeatedly across a range of candidate state numbers and selecting the value that optimizes an information criterion, most commonly the Bayesian Information Criterion (BIC) or the Akaike Information Criterion (AIC). Notably, the state number that minimizes BIC need not coincide with that which minimizes AIC. Following the recommendation of^26^, we used BIC to select the number of states in experiments that required state discovery. In some comparative analyses, however, we instead fixed the number of states in the PHMM to equal the ground-truth number specified in the MMPP simulations. This constraint was imposed to allow a direct comparison of PHMM and *NeuroSeq* under a matched state number. We emphasize that, in applied settings, inferring the number of HMM states is often computationally intensive (Supplementary Fig. S6) and can be error-prone^26^. Following specification of the number of latent states in the PHMM, the model’s transition structure and emission parameters (i.e., neuron-specific spike-rate distributions) were estimated. Parameter inference was conducted using the expectation–maximization (EM) algorithm^37^. Given the sensitivity of EM to initialization and its susceptibility to convergence to suboptimal local maxima, we performed multiple random initializations (restarts), treating the number of restarts as a user-defined hyperparameter. Unless otherwise noted, all experiments used 50 restarts for both the standard and sticky PHMM. The spike counts for standard and sticky PHMM were binned at Δ*t* = 50 ms, following Li and La Camera ^26^ . This bin size sets the temporal resolution at which the PHMM can express state transitions and was held fixed across conditions to maintain a consistent baseline configuration.

### GC recording

The experiment described in this study was conducted using a single adult male wild-type C57BL/6J mouse obtained from The Jackson Laboratory (Bar Harbor, ME). After arrival at the animal facility, the mouse was kept on a 12 h/12 h light–dark schedule with free access to food and water. Training and recording sessions took place during the light phase. All procedures were reviewed and approved by the Florida State University Institutional Animal Care and Use Committee under protocol PROTO202100006. The surgical and recording approach was described in detail in previous work^38–42^. Mice were anesthetized by intraperitoneal injection of ketamine (25 mg/ml) and dexmedetomidine (0.25 mg/ml). Anesthetic depth was monitored by respiratory rate and whisker/tail reflexes, and body temperature was maintained at 35°C with a heating pad (DC temperature control system, FHC, Bowdoin, ME). At surgical anesthesia, the head was shaved, disinfected with iodine and 70% alcohol, and secured in a stereotaxic frame. A craniotomy over left gustatory cortex (AP: +1.2 mm and ML: +3.5 mm relative to bregma) was made to implant a movable array of eight tetrodes plus a reference wire (Sandvik-Kanthal, PX000004, Palm Coast, USA; impedances: 200–300 kΩ for tetrodes, 20–30 kΩ for reference). A second opening over visual cortex allowed placement of a ground wire (A-M Systems, catalogue no. 781000) 300 µm below the surface. During surgery, tetrodes/reference were advanced 0.2 mm below cortex, then lowered 200 µm before the first recording day and 80 µm after each session. Tetrodes, ground wire, and a head-restraint screw were fixed with dental acrylic. Animals recovered for 1 week before water restriction and received carprofen (20 mg/kg daily for 3 days) starting on postoperative day 1. Signals were recorded with a Plexon OmniPlex system, bandpass-filtered (300–6000 Hz) and sampled at 40 kHz. Spikes were sorted with Kilosort^43^ (GPU/CUDA/MATLAB), manually curated in Phy, and quality metrics computed with SpikeInterface-based scripts^44^. For the NeuroSeq analysis, we included only units that met the following quality criteria: mean firing rate *>*0.3 Hz, signal-to-noise ratio (SNR) *>*3.0 and inter-spike-interval (ISI) violation rate *<*0.2. During recording sessions, the mouse was restrained head and positioned in front of a licking spout. Lick events were detected using an infrared beam positioned immediately below the spout, and fluids were delivered by gravity via computer-controlled 12 V solenoid valves (Lee Company, Westbrook, CT). The valve output was calibrated daily to deliver 3 *µ*l per delivery.

In each trial, the first lick triggered the delivery of one of four tastants presented in pseudo-random order: sucrose (0.1 M), NaCl (0.05 M), citric acid (0.01 M) or quinine (0.001 M). During a 1475 s session, each tastant was administered 20 times. The mouse had been exposed to all four tastants in previous sessions and was therefore familiar with the stimulus set.

*NeuroSeq* was applied to the full recording treated as a single continuous time series, using *T* = 500 ms and the same Louvain resolution range as that used for the synthetic data. As referenced in the Results, the post-delivery analysis window comprised the 3 s interval following tastant delivery. Tastant identity was decoded from activity within this window (Supplementary Fig. S7). Each tastant delivery constituted one trial, represented by the fraction of the window occupied by each of the 14 recovered state classes. For the behavioral control analysis, trials were instead represented by three licking measures: the number of licks within the window, the duration of the first lick bout, and the number of licks in that bout. Features were standardized across trials, and nearest-centroid classification was evaluated using leave-one-out cross-validation. In each fold, the centroid for the class of the held-out trial was computed without that trial. Chance accuracy was defined as the reciprocal of the number of tastant classes. Statistical significance was assessed against a null distribution generated by 2,000 label permutations, with the full cross-validation procedure repeated for each permutation. Decoding was performed for all four tastants (80 trials) and for the three tastants remaining after sucrose was excluded (60 trials).

### Publicly available Neuropixels recording

To test *NeuroSeq* outside the gustatory cortex and with larger ensembles, we analyzed a publicly available Neuropixels recording from the Allen Brain Observatory Visual Coding dataset^31^, “functional connectivity” stimulus set (DANDI 000022; subject 744912845, session 766640955). We used units from primary visual cortex (VISp, *n* = 55) and dentate gyrus (DG, *n* = 62), retaining units with inter-spike-interval violations *<* 0.5, amplitude cutoff *<* 0.1, presence ratio *>* 0.90, and a quality label of “good” in the Allen quality metrics. *NeuroSeq* was applied independently to each region over the same interval (3498–4398 s), which spans a block of drifting gratings presented at four angles (0, 45, 90 and 135^*°*^) and two contrasts (0.1 and 0.8), using *T* = 500 ms and the same range of Louvain resolutions as above. Grating times and parameters, running speed, and pupil area were introduced only after the state sequences had been inferred. These data are available from the DANDI archive and were not collected for this study.

### Statistical analysis

Each synthetic experimental condition (e.g., one combination of ensemble size, number of states and recording duration) was treated as an independent experiment. Within each condition, the three methods were compared using a Friedman test with replicate as a blocking factor, followed by post hoc Wilcoxon signed-rank tests for all three pairwise comparisons; Holm correction was applied within each experimental condition. No multiple-comparison correction was applied across conditions. Between-condition comparisons (unpaired) were performed using the Kruskal–Wallis test, followed by Mann–Whitney U tests with Holm correction. For Supplementary Fig. S5, in which five model fits were compared within a single condition, the Friedman test was followed by Wilcoxon signed-rank tests with Holm correction across all ten pairwise comparisons. Analyses of the gustatory cortex recordings used Mann–Whitney U tests and Spearman rank correlations.

## Data and code availability

NeuroSeq source code and a graphical user interface are available at *https://github.com/rbertram/NeuroSeq*. Processed data underlying the figures (CSV files) are available from Zenodo (DOI: *https://doi.org/10.5281/zenodo.25101988*). The publicly available Neuropixels dataset analyzed here is available via DANDI (DANDI 000022; subject 744912845, session 766640955).

### Acknowledgments

We thank our colleagues for their feedback on early drafts. We also acknowledge the assistance of the TeXGPT integrated AI tool in Overleaf for editing assistance, sentence structural variations, and improving the overall readability of the manuscript. All content was generated, critically reviewed and approved by the authors, who take full responsibility for the accuracy and integrity of the work. This work was funded by the National Science Foundation, grant number DMS 2324962 (RB and RV) and by NIH-NIDCD grant T32 DC000044 to KEO.

## Supplemental information

See Supplemental Figures S1–S8 and their legends in the PDF.

## Supplemental information

**Figure S1:**
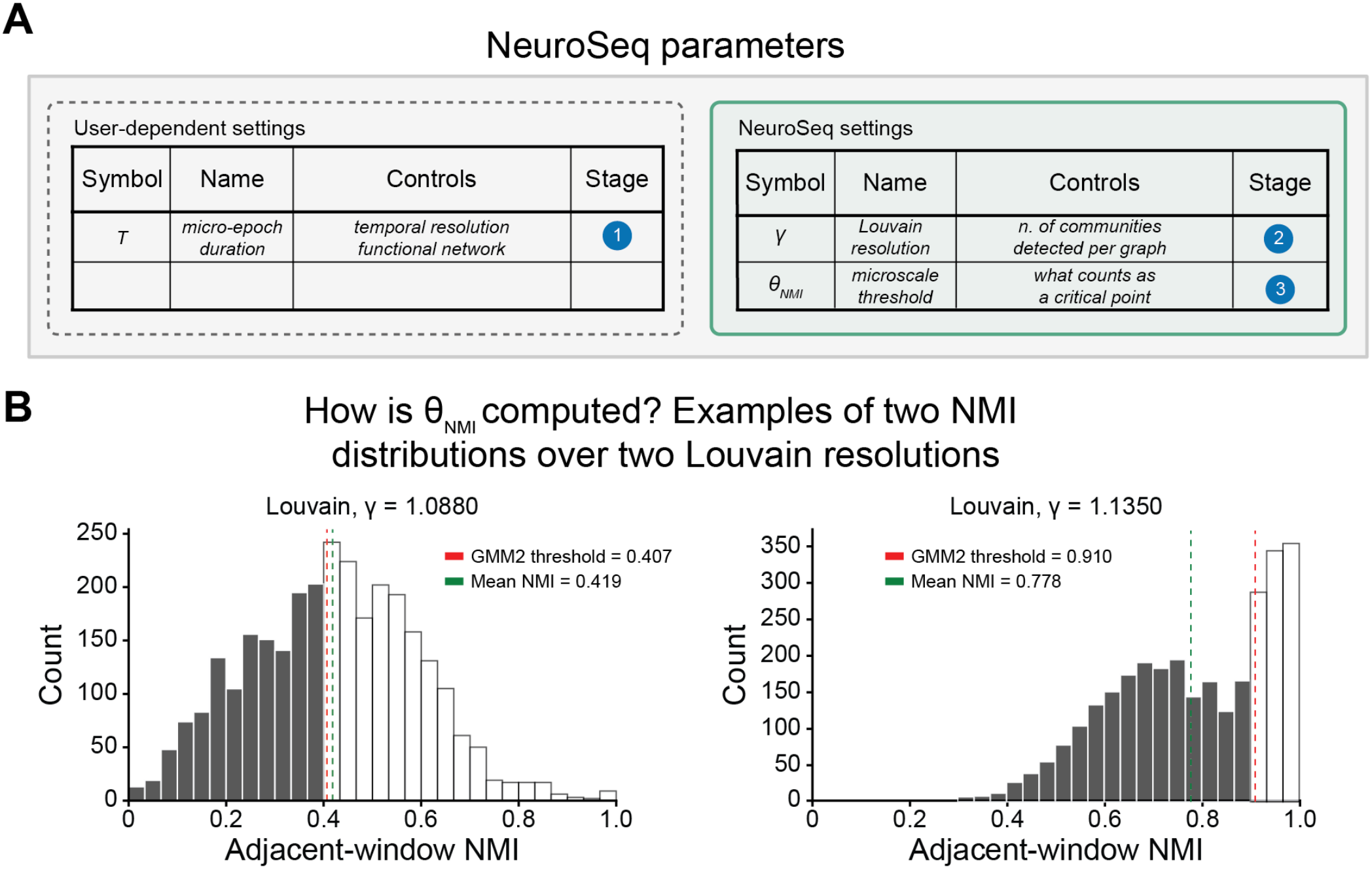
**(A)** The parameters of *NeuroSeq*. The micro-epoch duration *T* is chosen by the user and sets the temporal resolution of the functional networks (step 1). The Louvain resolution *γ* (step 2) and the microscale threshold Θ_NMI_ (step 3) are set by *NeuroSeq* itself: *γ* is swept over a range of values and Θ_NMI_ is estimated from the data at each resolution (Methods). **(B)** Distributions of the NMI between consecutive micro-epochs, for two values of the Louvain resolution *γ*. Gray bars are the NMI values falling below Θ_NMI_, that is, the time points designated as critical points; white bars are the values above threshold. In the left panel (*γ* = 1.088), the distribution is unimodal and the two-component Gaussian mixture model gives a threshold value (red, 0.407) almost identical to the distribution mean (green, 0.419). In the right panel (*γ* = 1.135), the distribution is bimodal and the GMM gives a threshold value (0.910) substantially different from the distribution mean (0.778).

**Figure S2:**
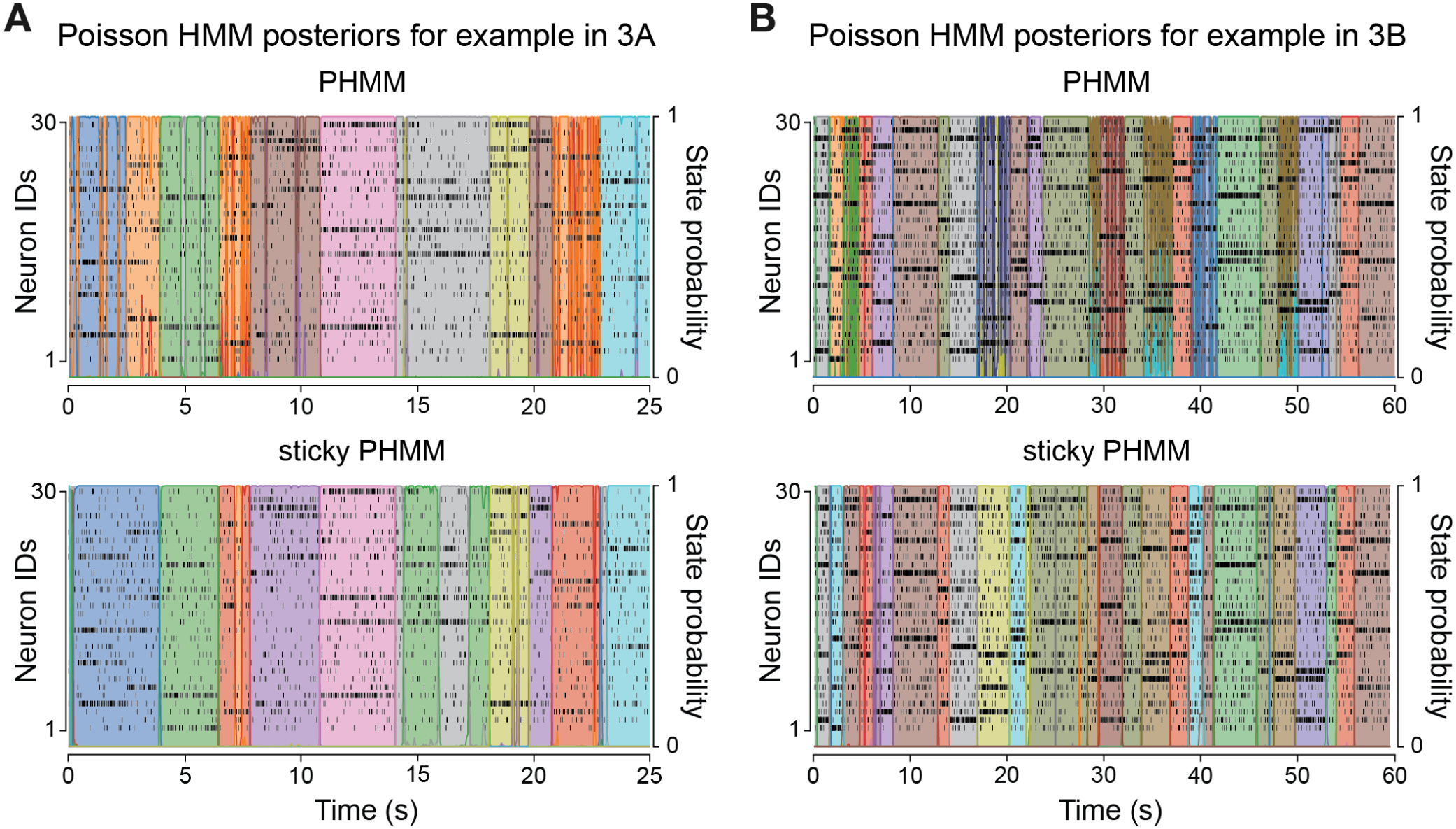
The two examples shown in Fig. 3, with the posterior state probabilities from which the PHMM state sequences are derived. In each sub-panel, black ticks are the spikes of the 30 recorded neurons and the colored traces give the posterior probability of each state of that fit (right axis), the panel being shaded at each moment by the state with the highest posterior. **(A)** The 10-state example of Fig. 3A, over the full 25 s recording, for the standard PHMM (top) and the sticky PHMM (bottom). **(B)** The 20-state example of Fig. 3B, over 60 s, in the same arrangement. Both models were given the true number of states.

**Figure S3:**
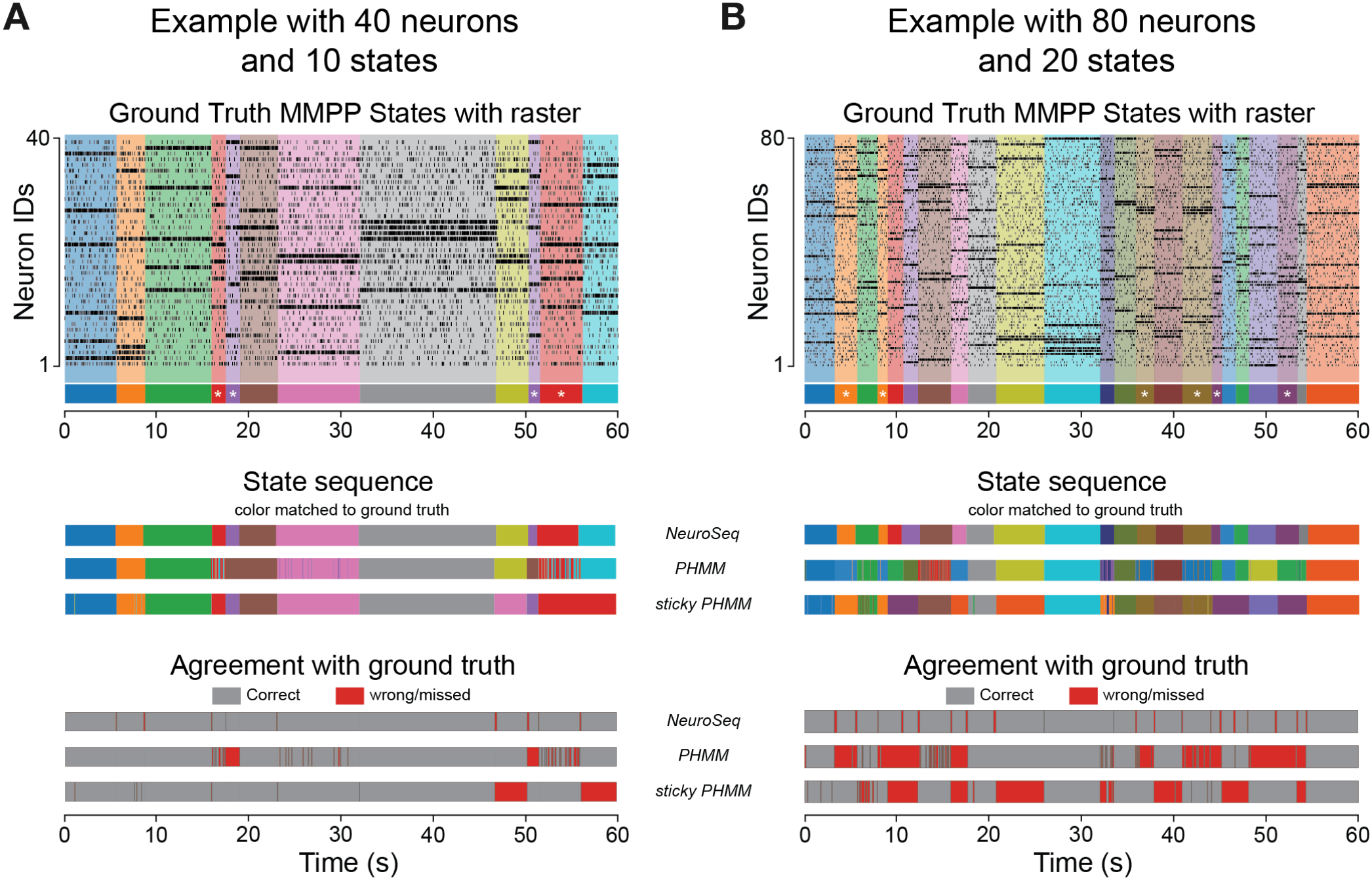
**(A)** Ground truth raster data for 40 neurons, generated with the MMPP algorithm and containing 10 states; the full 60 s recording is shown. Asterisks beneath the raster mark states that occur more than once in the sequence. Immediately below the MMPP are the state sequences generated by *NeuroSeq* (with *T* = 500 ms), standard PHMM, and sticky PHMM, each color matched to the ground truth states. Both PHMMs were given the true number of states (Methods). The bottom bars indicate agreement of the three methods with the ground truth state sequence. Gray indicates agreement, red indicates disagreement. **(B)** Performance with 80 neurons and a ground truth sequence of 20 states, also over the full 60 s recording.

**Figure S4:**
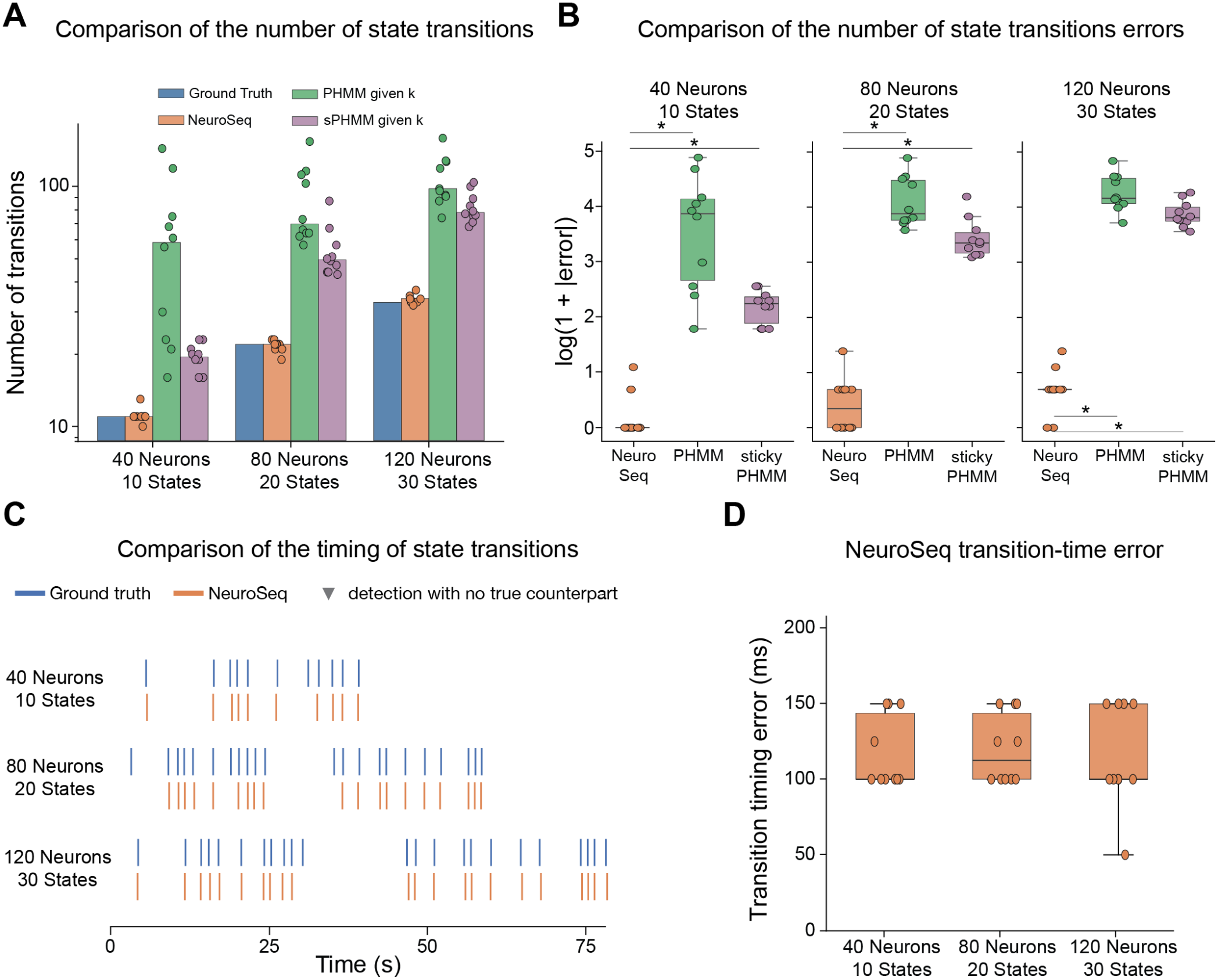
Conditions of 40 neurons and 10 states, 80 neurons and 20 states, and 120 neurons and 30 states, over recordings of 60, 60, and 120 s. **(A)** Comparison of the number of state transitions in the ground truth, *NeuroSeq*, standard PHMM, and sticky PHMM. For the PHMM methods, the number of Markov states is set at 10, 20 or 30. **(B)** Comparison of the errors in state transitions between the three methods. **(C)** Three examples of the timing of state transitions for the ground truth data and the *NeuroSeq* state sequences. **(D)** Quantification of timing errors in *NeuroSeq* state changes compared with ground truth data.

**Figure S5:**
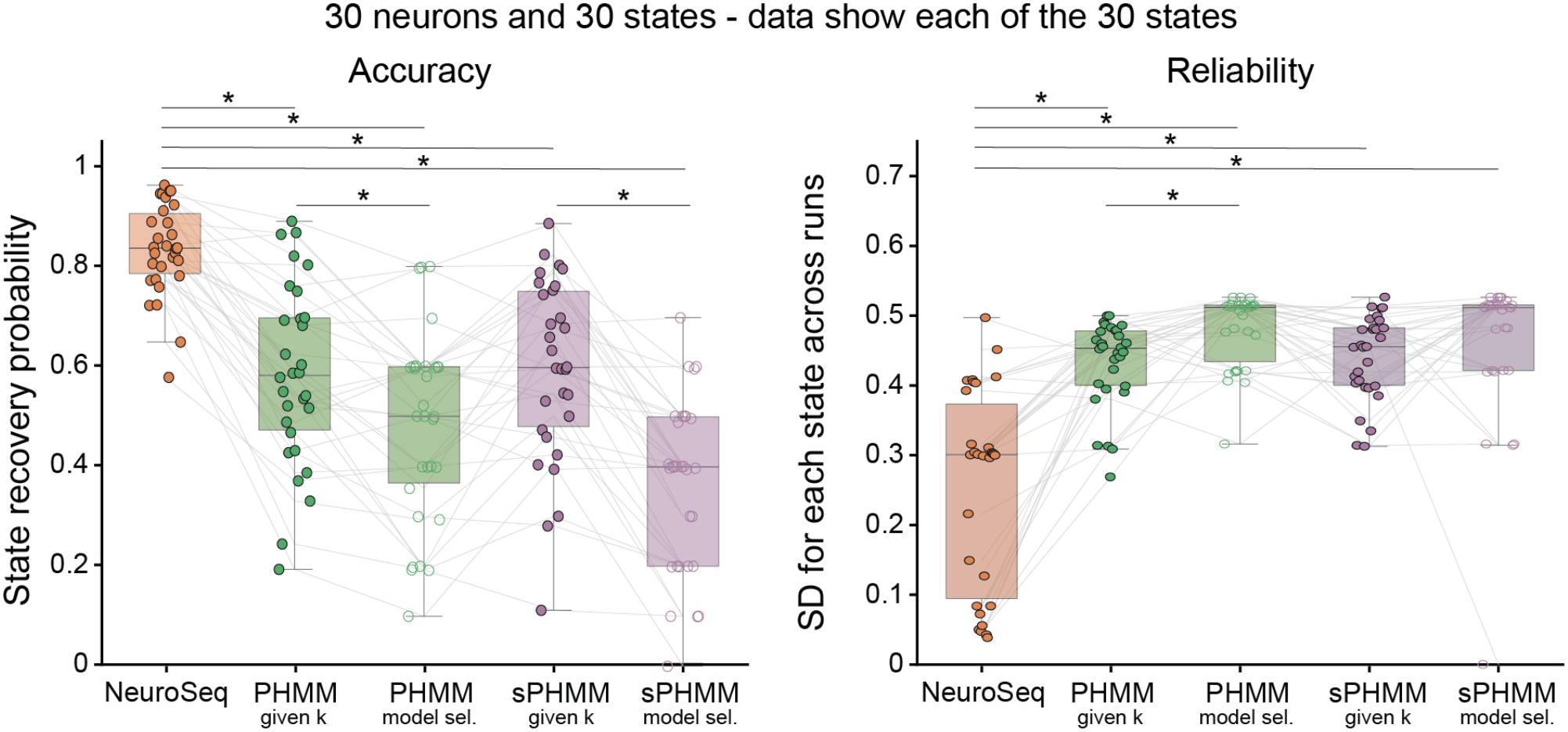
The 30-neuron, 30-state condition, with each PHMM fitted twice: once given the true number of states (*given k*, filled symbols) and once with the number selected by BIC (*model sel*., open symbols). Each point is one of the 30 ground truth states and gray lines join the same state across methods. **Left**, accuracy: the fraction of a state’s total duration assigned the correct label, averaged over the 10 replicates, as in Fig. 5. **Right**, reliability: the standard deviation of that fraction across the 10 replicates, so that lower values indicate a more reproducible assignment. Boxes give the median and interquartile range and whiskers extend to 1.5 times the interquartile range. Asterisks denote *p <* 0.05 (Wilcoxon signed-rank, Holm-corrected over all ten pairwise comparisons). Marked are the comparisons of *NeuroSeq* against each PHMM fit and of *given k* against *model sel*. within each PHMM variant; the four comparisons between the two PHMM variants are included in the correction but are not shown.

**Figure S6:**
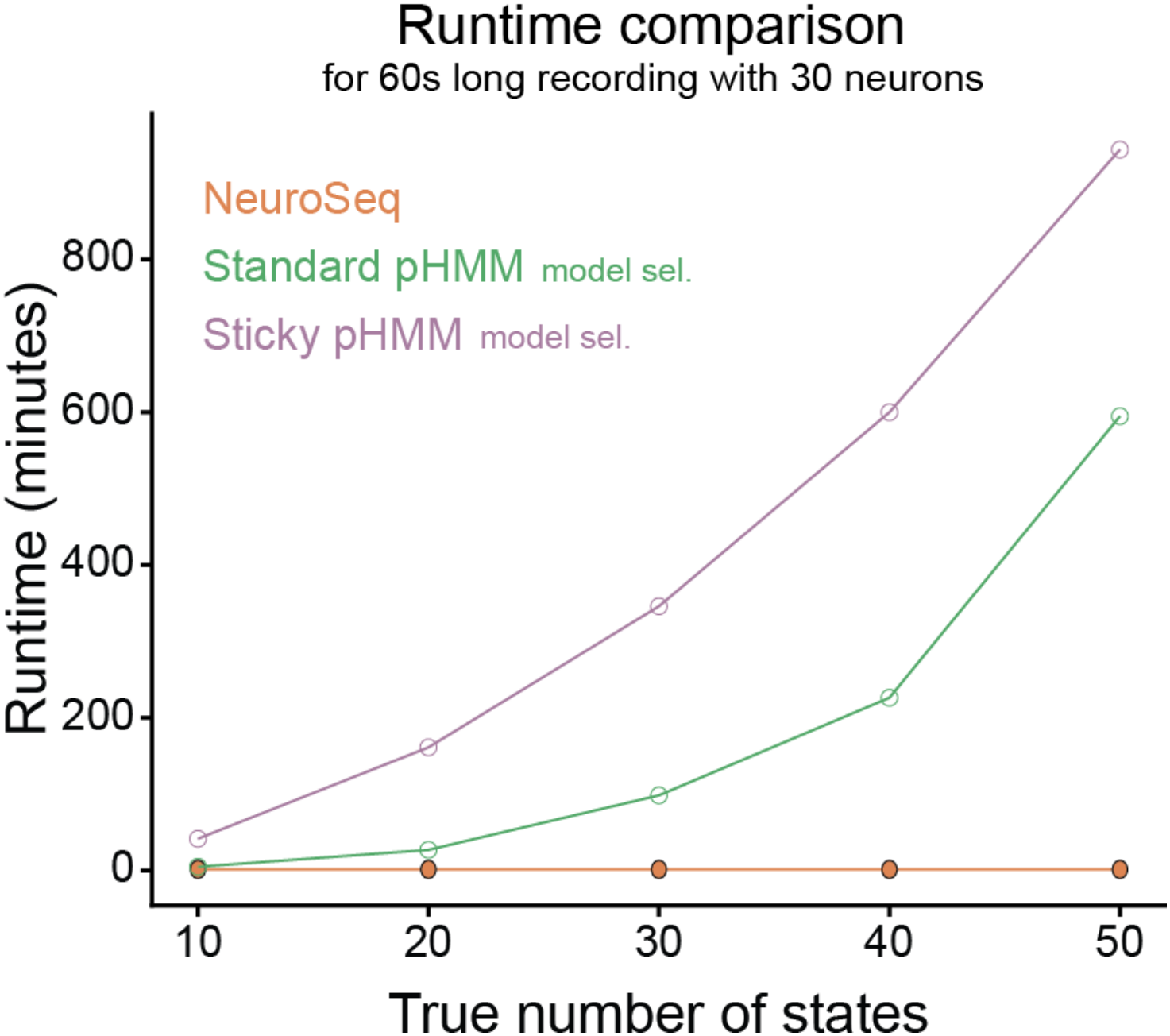
Time required to analyze a single 60 s recording, as a function of the number of states in the ground truth sequence. The two PHMM curves include the model-selection step, in which the model is refitted across a range of candidate state numbers and the best-scoring fit retained; at 50 states this amounts to approximately 10 h for the standard PHMM and 15 h for the sticky variant. *NeuroSeq* infers the number of states as part of the analysis, and its runtime is negligible on this scale. For the standard and sticky Poisson hidden Markov models (PHMMs), the minimum number of candidate states was fixed at 2, while the maximum number was varied from 10 to 50 according to each case. For each candidate number of states, we used 50 random initializations and selected the best-fitting model using the Bayesian Information Criterion (BIC). All runtime analyses were performed on an Acer Nitro N60-640 desktop computer equipped with an Intel Core i7-14700F processor (20 physical cores, 28 logical processors, maximum frequency of 5.4 GHz) and 32 GB of RAM, running Linux.

**Figure S7:**
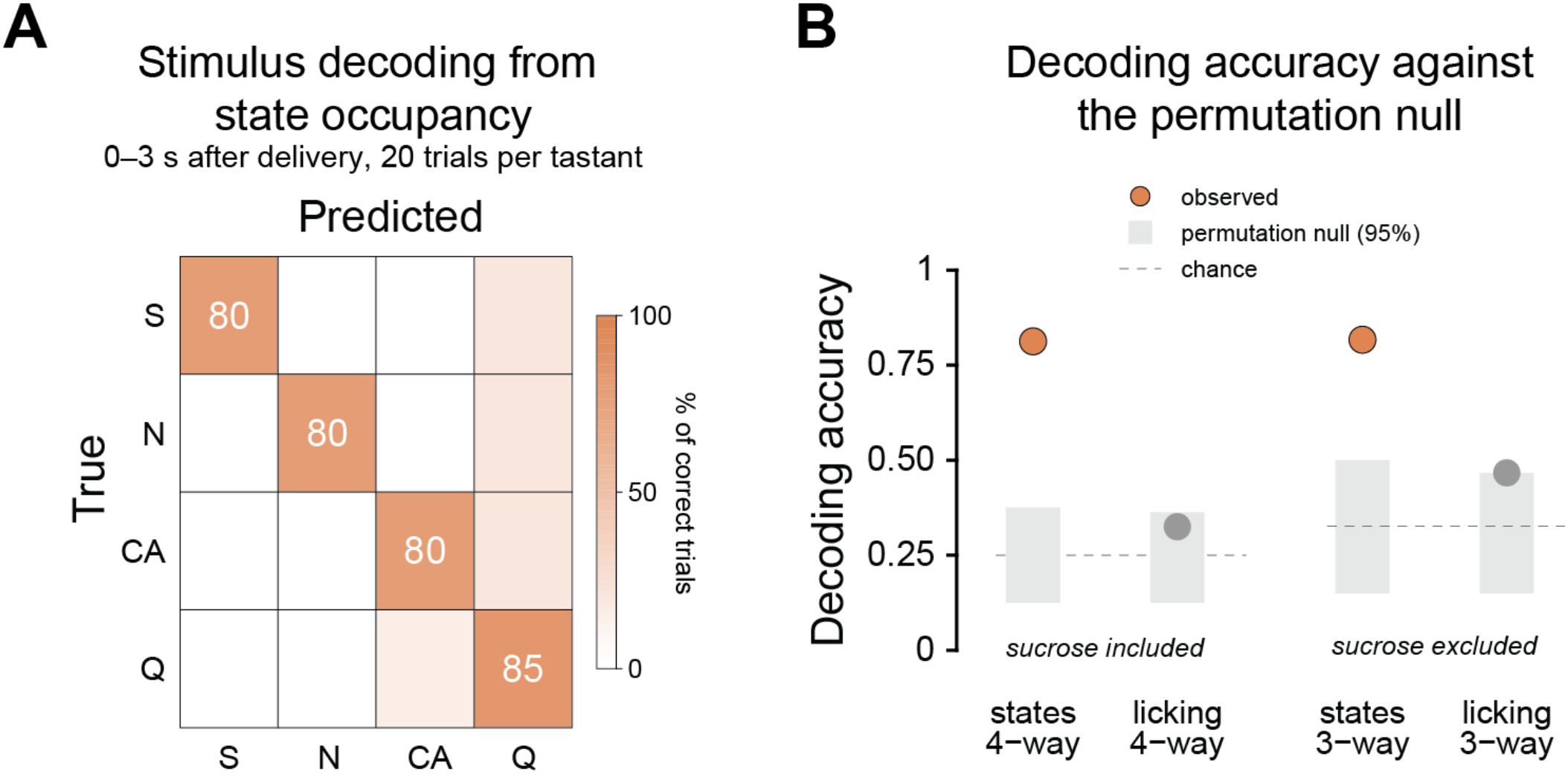
We decoded delivered tastants from the *NeuroSeq* state sequence in the session in Fig. 6. For each delivery, we summarized the following 3 s as the fraction of time spent in each of 14 recovered state classes, then trained a nearest-centroid classifier and evaluated it with leave-one-out cross-validation across 80 trials (Methods). **(A)** Confusion matrix: percent of the 20 trials per tastant assigned to each class (diagonal values shown). S, sucrose; N, NaCl; CA, citric acid; Q, quinine. **(B)** Decoding accuracy (orange) versus shuffled-label performance (gray; central 95% of 2000 permutations) using state occupancy and, as a control, lick measures from the same windows (lick count, first-bout duration, and licks in that bout). Left: all four tastants. Right: repeat with sucrose excluded. Dashed lines indicate chance.

**Figure S8:**
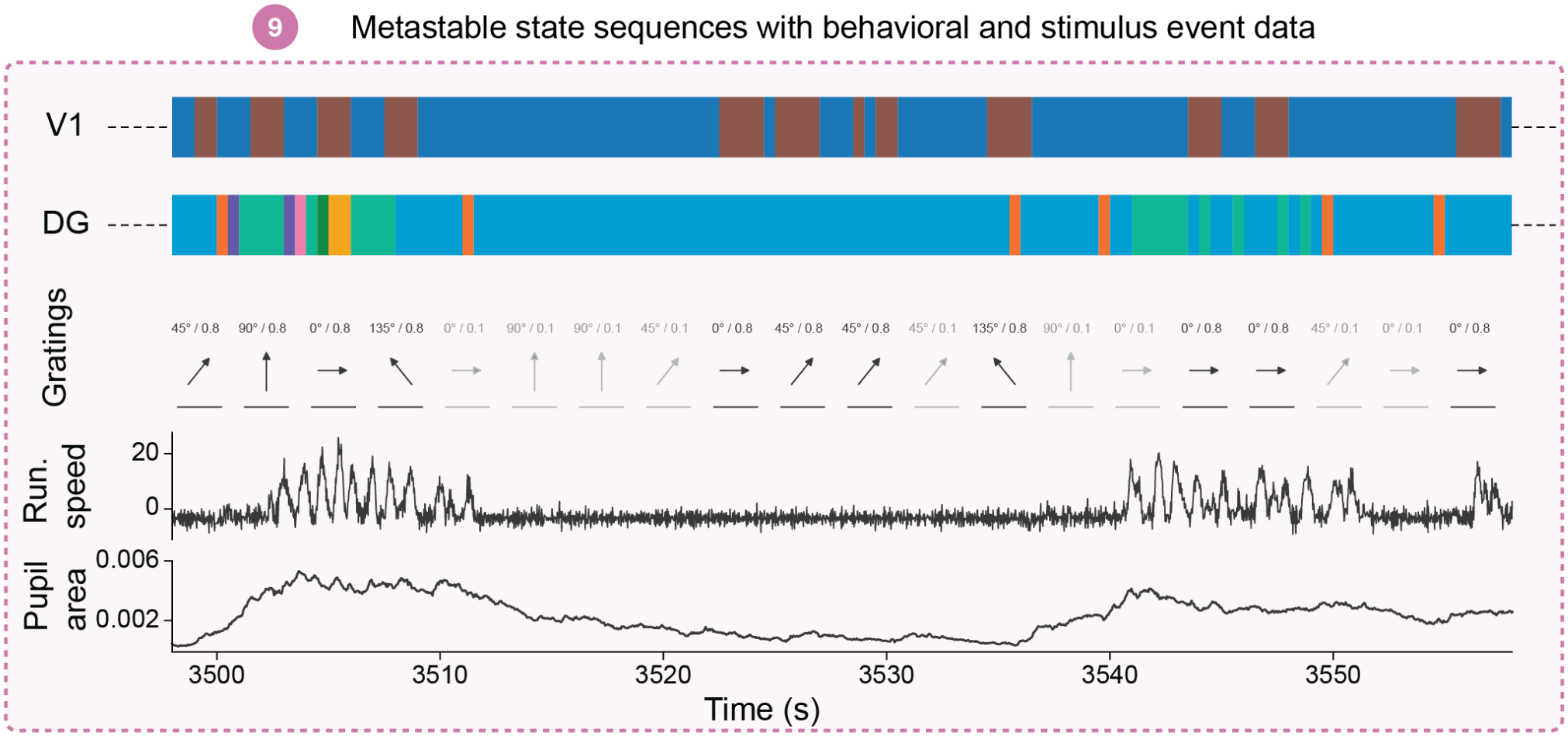
*NeuroSeq* applied to simultaneously recorded visual cortex and dentate gyrus. *NeuroSeq* was applied to a publicly available Neuropixels recording from the Allen Brain Observatory Visual Coding dataset^31^ (DANDI 000022; subject 744912845, session 766640955), in which primary visual cortex (V1, 55 neurons) and dentate gyrus (DG, 62 neurons) were recorded simultaneously. The two regions were analyzed independently, each as a single continuous time series, using the same parameters as for the synthetic and GC analyses (*T* = 500 ms and the same range of Louvain resolutions). *NeuroSeq* recovered 2 state classes in V1 and 8 in DG. A 60 s excerpt is shown (3498–3558 s). **Top**, the inferred state sequences for the two regions. Colors denote state classes and are assigned separately within each region; they are not comparable between the two rows. **Middle**, the drifting gratings presented in the excerpt, each labeled by angle and contrast and drawn in black (contrast 0.8) or gray (contrast 0.1). **Bottom**, running speed and pupil area in the excerpt, in the units of the deposited data. Grating times and parameters, running speed, and pupil area were not available to *NeuroSeq* and were introduced only after the state sequences had been inferred. In this excerpt, departures from the dominant V1 state are concentrated during the high-contrast gratings, whereas the DG sequence co-varies with running and pupil rather than with the gratings.

